# Phenotype bias can overpower natural selection during protein evolution

**DOI:** 10.64898/2026.12.21.775889

**Authors:** Andrei Papkou, Andreas Wagner

**Affiliations:** ALLOX, Parc Científic de Barcelona, Barcelona, Spain; Department of Evolutionary Biology and Environmental Studies, University of Zurich; Zurich, Switzerland; Swiss Institute of Bioinformatics; Lausanne, Switzerland; The Santa Fe Institute; Santa Fe, NM, USA

## Abstract

Protein evolution occurs in a vast space of DNA sequences, in which some proteins can be easier to find than others, because they are encoded by more DNA sequences. As a result, evolution may be biased towards proteins that are easier to find even when such proteins convey lower fitness than rare proteins. We demonstrate that this is the case, with experimental data from a recently mapped *E. coli* fitness landscape. In this landscape fitness was measured for 14,853 DNA sequences (genotypes) encode 800 amino acid sequences (phenotypes) of the antibiotic resistance protein dihydrofolate reductase (DHFR). We computationally studied the adaptive evolution of populations on this landscape, and find that amino acid sequences encoded by more synonymous genotypes evolve up to 500 times more frequently than rare sequences. This holds even when rare amino acid sequences convey higher fitness. This phenotype bias persists in very small and very large populations, at both low and high mutation rates. Our work shows that phenotype bias can overpower selection across a broad range of evolutionary conditions, and dominate the outcome of adaptive evolution. Because this bias is caused by the degeneracy of the genetic code, it may be important for the evolution of all proteins.

## Introduction

Protein evolution can be viewed as a search for protein-coding DNA sequences that maximize the fitness of organisms^1^. Because different amino acids are encoded by different numbers of codons, some amino acid sequences are encoded by many more DNA sequences than others^2^. For example, the five amino acid leucine motif LLLLL is encoded by 7776 DNA sequences, whereas the five methionine motif MMMMM is encoded by only one DNA sequence. This also means that any search through a sequence space – a collection of all DNA sequences of a given length – is much more likely to uncover some amino acid sequences than others. In other words, protein evolution may be intrinsically biased toward certain amino acid sequences that are easier to find, which may be different from the sequences with the highest fitness. This tendency of evolution to preferentially encounter more abundant phenotypes is known as phenotype bias^3–7^.

In general, a phenotype bias can exist in any genotype–phenotype map (Fig. 1A) where multiple genotypes encode the same phenotype^5,8–12^. Many biological genotype–phenotype maps show strong phenotype biases. These include maps of genotypes to computationally predicted RNA secondary structures^5,8,10^, protein quaternary structures^9^, gene expression phenotypes^13^, and the affinity of transcription-factors to DNA^14^. In such maps phenotypes encoded by more genotypes have been discovered more often during organismal evolution, and may sometimes be favored over rarer phenotypes with higher fitness^10,15^. A recent empirical study showed that phenotype bias in hormone receptor genotype–phenotype maps may have influenced the evolution of receptor-DNA binding specificity^16^. Beyond that, empirical evidence for phenotype biases and their consequences for evolution remains limited^5,14^.

**Figure 1.**
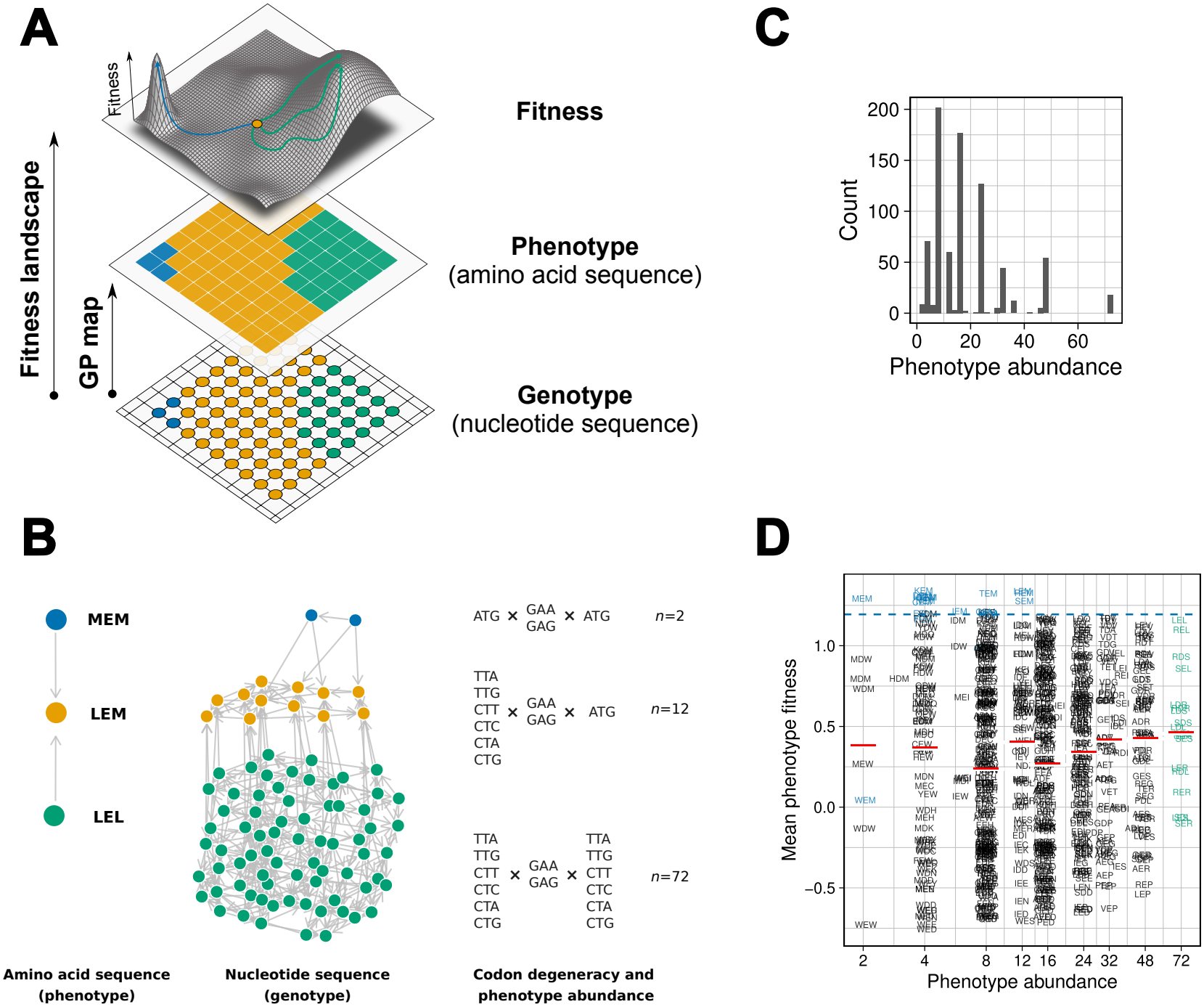
Phenotype abundance and fitness in the DHFR genotype-phenotype map. **A. Mapping of genotypes to phenotypes and to fitness.** The relationship between genotypes, phenotypes, and fitness for protein coding genes. We consider nucleotide sequences as genotypes (circles at the bottom level). Genotypes of the same color encode the same amino acid sequences, which we consider as a phenotype (middle). The different number of genotypes per phenotype results in a different abundance of the phenotypes, with some phenotypes being more abundant (encoded by more genotypes) than others. Finally, genotypes and phenotypes can differ in their fitness (elevation in top panel). A genotype-phenotype map describes the relationship between genotype and phenotype (bottom and middle), whereas a fitness landscape describes that between genotypes and fitness (bottom and top), which can help to study the adaptive Darwinian evolution of a population. **B. Graph representation of phenotypes at the amino acid level and at the nucleotide level**. (Left) Large circles represent the amino acid sequences (phenotypes), LEL, LEM, and MEM. Arrows represent amino acid substitutions from the two lower-fitness phenotypes MEM and LEL to the higher-fitness phenotype LEM. (Middle) Small circles represent DNA sequences (genotypes) encoding LEL (green), LEM (yellow), or MEM (blue). Arrows show single fitness-increasing nucleotide substitutions that convert one genotype into another. These include synonymous substitutions (between circles of the same color) and nonsynonymous substitutions (between circles of different colors). (Right) Codon degeneracy and phenotype abundance: the codon combinations encoding each of the three phenotypes, together with the total number of such combinations (genotypes), *n*. Note that the number of genotypes per phenotype differs among the three phenotypes. **C. Distribution of the number of genotypes per phenotype**. The histogram shows the number of genotypes (nucleotide sequences) per phenotype (amino acid sequences) in our DHFR data set. The number of genotypes is 14,853 and the number of phenotypes is 800. **D. Phenotype abundance and fitness in the DHFR genotype-phenotype map.** The horizontal axis shows phenotype abundance (the number of genotypes per phenotype). The vertical axis shows phenotype fitness, calculated as the mean fitness of the genotypes representing each phenotype. Each three-letter label corresponds to one of the 800 phenotypes, with slight horizontal jitter added to improve legibility. Phenotypes with glutamic acid at position 27 and methionine at position 28 (27^Glu^-28^Met^) are shown in blue. The horizontal blue dashed line marks a fitness of 1.19, which separates the 20 highest-fitness phenotypes from the remaining phenotypes. Red horizontal dashes indicate the mean fitness for phenotypes with a given phenotype abundance. The 18 most abundant phenotypes (abundance = 72) are shown in green. None of them has a fitness exceeding 1.19.

Here, we consider amino acid sequences as phenotypes. We ask whether the universal genetic code generates a phenotype bias in protein evolution, and whether this bias is strong enough to affect the outcome of adaptive Darwinian evolution driven by natural selection. To our knowledge, this question has not been studied systematically, even though virtually all protein-coding genes are subject to such a bias.

Part of the reason is that addressing the question requires empirical fitness data, which allows the effect of phenotype bias to be compared with that of natural selection.

More specifically, it requires mapping a fitness landscape through systematic fitness measurements for most sequences in a sequence space of protein-coding genes^17–20^. In recent years, the fitness landscapes of a variety of proteins have been mapped. These include heat-shock proteins^17,19^, fluorescent proteins^21,22^, antibiotic resistance genes^18^, toxin-antitoxin systems^23^, and transcription factors^24^. However, most available protein fitness landscapes are not suited to answer the question we pose. First, they represent sequence space at the amino acid level, treating all DNA sequences encoding the same amino acid sequence as a single state^19,20,23^. They therefore do not explicitly represent the underlying genotype–phenotype map, in which amino acid sequences (phenotypes) differ in the number of DNA sequences (genotypes) that encode them (Fig. 1B). Second, most studies have measured fitness for only one or a few codon combinations per amino acid sequence. They therefore cannot directly evaluate the fitness effects of all or even most possible evolutionary paths through DNA sequence space. The few studies that measured fitness across all synonymous genotypes for any one amino acid are too small to study the effects of phenotype bias^25,26^.

Here, we study phenotype bias in a large experimentally mapped fitness landscape of an *E. coli* gene that encodes the metabolic enzyme dihydrofolate reductase (DHFR). We focus on a subset of 14,853 DNA sequences that encode 800 DHFR amino acid sequences, most of which produce functional variants of the enzyme. Our data set comprises fitness measurements for 99.8% of all synonymous genotypes encoding each amino acid sequence. We show that amino acid sequences encoded by many genotypes, even when they have lower fitness, can evolve more frequently than those encoded by fewer genotypes. This holds across a broad range of population genetic conditions, suggesting that phenotype bias may be broadly important in protein evolution.

## Results

### Phenotype abundance and fitness variation in the DHFR genotype–phenotype map

In a previous study^27^, we engineered an *E. coli* mutant library of dihydrofolate reductase (DHFR), an enzyme that plays an important role in *E. coli* metabolism and serves as a target for the antibiotic trimethoprim. Specifically, we edited the *E. coli* genome at the three consecutive codon positions 26-28 of DHFR by replacing them with all possible 64^3^ combinations of codons.

The mutated positions are located within the enzyme’s substrate binding pocket. They also interact with the antibiotic trimethoprim, which inhibits DHFR^18,28^. The enzymatic activity of DHFR correlates with *E. coli* growth rate^29,30^, which allowed us to measure the relative fitness of genotypes in competition experiments. Specifically, we exposed the library of genotypes to a sublethal dose of trimethoprim in six parallel selection experiments followed by deep sequencing. We inferred fitness from genotype frequency changes. Most genotypes (243,303 out of 261,332, or 93%) were nonfunctional – their fitness was no higher than that of DHFR genotypes with two stop codons^27^. The remaining, functional genotypes allowed cells to grow and divide during the experiment. Almost all of these genotypes encode either aspartic acid or glutamic acid at position 27. Since any phenotype bias only matters for functional phenotypes, we restricted our analysis to phenotypes with aspartic or glutamic acid at this position. This resulted in 800 phenotypes (20×2×20 possible amino acid combinations at positions 26–28). The resulting fitness landscape comprises fitness data for 99.8% of all possible codon combinations that encode these 800 phenotypes (14,853 genotypes out of 14,884 = 61×4×61).

A strong phenotype bias is evident in this genotype-phenotype map. Specifically, the number of synonymous codon combinations encoding each of these 800 phenotypes ranges from 2 to 72 (Fig. 1C), because different amino acids are encoded by different numbers of codons in the universal genetic code. For example, the amino acid sequence 26^Met^-27^Glu^-28^Met^, written as MEM for brevity, is encoded by only 2 synonymous genotypes (1 × 2 × 1), since methionine has one codon and glutamic acid has two. In contrast the sequence 26^Leu^-27^Glu^-28^Leu^, or LEL, has 72 synonymous genotypes (6 × 2 × 6), because leucine is encoded by six codons (Fig. 1B). For the purpose of this work, we define a phenotype’s *abundance* as the number of synonymous genotypes encoding it.

In our genotype–phenotype map, most phenotypes (712/800, 89%) have an abundance of at least eight genotypes, and 134 phenotypes (134/800, 17%) have an abundance of 32 or more genotypes. We refer to phenotypes with an abundance below 8 as rare (n=88), and to those with an abundance equal to or greater than 32 as frequent (n=134). Because the DHFR phenotypes differ up to 36-fold in their abundance (Fig. 1C), we hypothesized that abundant phenotypes are more likely to be discovered by an evolving population. However, abundant phenotypes may have low fitness and be disfavored by natural selection, so it is not obvious whether the most abundant or the fittest phenotypes will arise and spread in an evolving population.

An association between abundance and fitness exists for a subset of our data. Specifically, although abundance and mean fitness are not associated for all of our 800 phenotypes (Spearman’s ρ = 0.04, p = 0.27, n=800 phenotypes, Fig. 1D), among high fitness phenotypes low abundance is associated with high fitness (Fig. S1 and S2). This association can be partly explained if one considers that many high fitness phenotypes have methionine at position 28 (in combination with 27^Glu^), which is encoded by a single codon. For example, 18 of the 19 highest-fitness phenotypes contain 27^Glu^28^Met^ (Fig. 1D). By contrast, the 18 most abundant phenotypes, each encoded by 72 genotypes, contain leucine, serine, or arginine at position 28 and all have lower fitness than the 27^Glu^28^Met^ group. Consequently, phenotype bias and natural selection would indeed favor different subsets of DHFR phenotypes.

### Variation in phenotype abundance causes a phenotype bias

To determine which DHFR phenotypes are encountered during evolution, we studied how populations evolve on the DHFR fitness landscape. When modeling evolving populations we assumed that new variation is introduced through single-nucleotide mutations, such that each mutation converts a genotype on the landscape into a neighboring genotype. Note that not every mutation changes a phenotype. Specifically, of the 146,960 possible mutational steps, 38,615 (26%) are synonymous, i.e., they do not change the amino acid sequence. Many synonymous mutations affect fitness, although their fitness effects are smaller than those of nonsynonymous mutations (median effect: 0.06 versus 0.29; Wilcoxon rank-sum test, W = 3,404,083,246, p < 2.2 × 10^-16^, Fig. S3).

We also assumed that selection is strong and mutations are sufficiently rare such that a new beneficial mutation either becomes fixed or goes extinct before the next mutation occurs. In other words, we assumed that evolution occurs in the strong-selection weak-mutation regime (SSWM)^31^. In this regime, populations are effectively monomorphic most of the time, and adaptive evolution can be approximated as an adaptive walk in which a population moves through successive mutation-fixation steps between genotypes on the landscape. The SSWM regime is biologically appropriate, because we consider the evolution of a small genomic region (7 nucleotides) in an organism with a low mutation rate of 2.2×10^-10^ nucleotide changes per site and generation^32^. With an *E. coli* effective population size of 10^8^ cells this corresponds to ∼0.15 mutations per generation, and an even lower rate for beneficial mutations. To study population evolution, we performed 100,000 adaptive walks, each starting from genotypes that encodes a phenotype within the bottom 10% of the fitness distribution (Methods). The fixation probability of each new mutation in these walks is given by well-established population genetic theory^33,34^ (Methods). To quantify how often each phenotype is encountered, we defined its encounter frequency *E_P_* as the number of adaptive walks in which phenotype *P* was visited at least once (Methods). Confirming our hypothesis, the greater the abundance of a phenotype, the more often it is encountered during evolution (Spearman’s ρ = 0.30, p = 8.4×10^-17^, Fig. 2A). For example, populations are almost six times more likely to encounter frequent phenotypes (≥32 genotypes) than rare ones (<8 genotypes) (Wilcoxon test W = 8105, p = 2.0×10^-12^; fold difference = 5.80 [95% CI: 3.44–10.02]).

**Figure 2.**
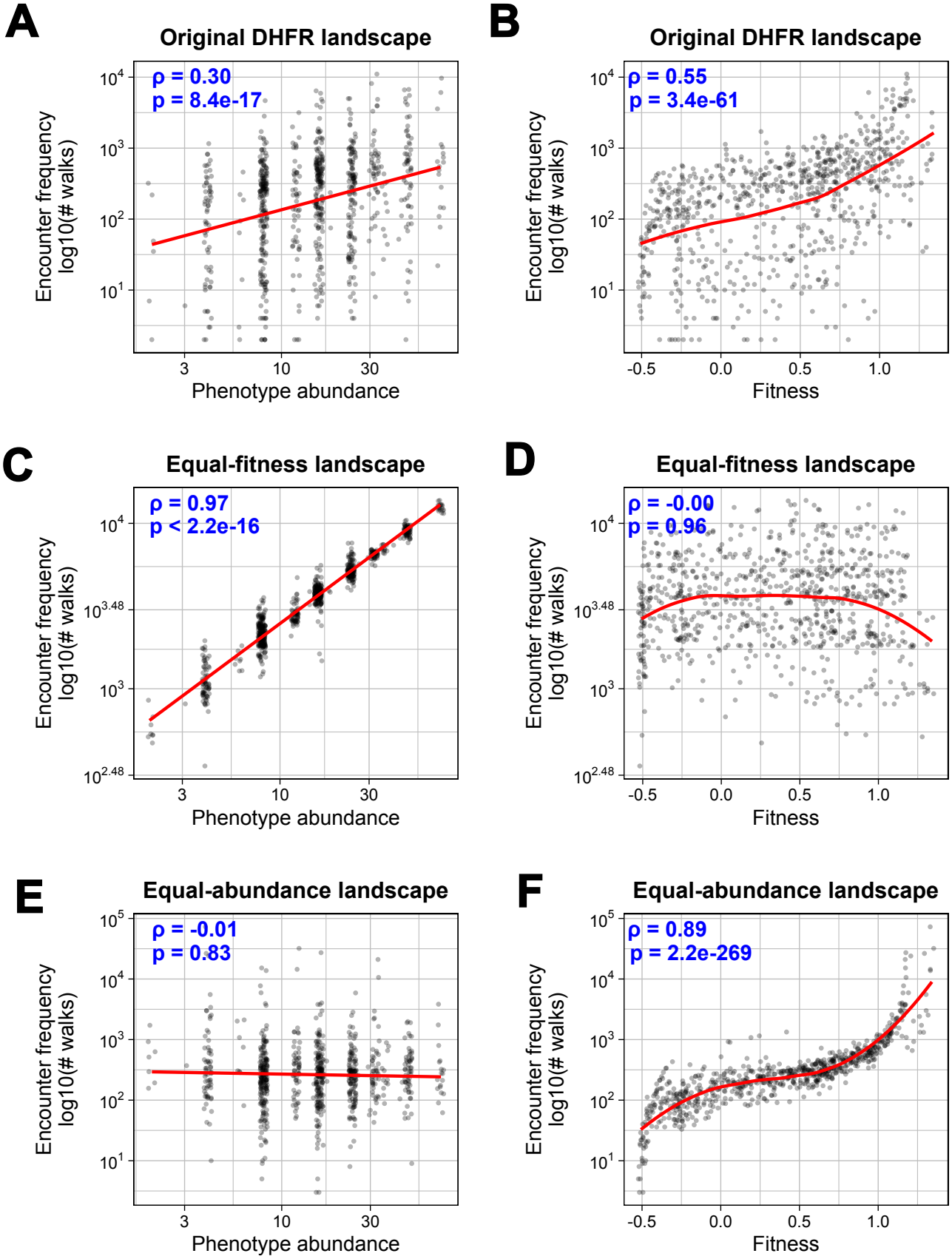
Phenotype abundance and fitness jointly determine encounter frequency. Encounter frequency is plotted against phenotype abundance (A, C, E) and mean phenotype fitness (B, D, F). **A, B,** DHFR landscape. **C, D**, Equal-fitness DHFR landscape, in which all genotypes are assigned the same fitness while preserving the original genotype–phenotype map. **E, F,** Equal-abundance landscape, in which each phenotype is represented once and assigned the mean fitness of all genotypes encoding it. Encounter frequency and phenotype abundance are shown on logarithmic scales. Red lines are least-squares linear regressions (A, C, E) and loess curves (B, D, F) on these scales. Each panel also shows Spearman’s rank correlation coefficient *ρ*, and the *P*-value of a test of the null hypothesis that *ρ* = 0.

Remarkably, the most frequently encountered phenotypes were not the fittest, even though encounter frequency *E_P_* correlated more strongly with fitness (Spearman’s ρ = 0.55, p < 2.2×10^-16^, Fig. 2B) than with abundance. For example, the 20 most frequently encountered phenotypes had an average fitness rank of 45 out of 800 and a mean fitness 16% below the global maximum (1.12 ± 0.07 versus 1.34). None of them belonged to the high-fitness group with 27^Glu^28^Met^. Most phenotypes with high *E_P_* combined moderate-to-high abundance (median = 32 genotypes) and relatively high, but not maximal, fitness (Fig. S4). These results suggest that both the abundance of phenotypes and their fitness contribute to *E_P_*.

Thus far, we considered a phenotype as being encountered during an adaptive walk even when the phenotype was transient, i.e., the adaptive walk continued to another phenotype. Next we asked whether phenotype bias also affects the end points of adaptive walks. These are the peaks of fitness landscapes, genotypes from which no single mutation can improve fitness further. The DHFR landscape contains 74 such peaks, which encode 41 phenotypes. Peak phenotypes with high abundance were 4.7-fold more likely to be reached than those with low abundance (Wilcoxon test, W=49, p=0.048; 95% CI: 1.15–11.85; Fig.3A). For example, peaks encoding the abundant phenotypes TDT (abundance = 32, fitness = 1.17) and LEL (abundance = 72, fitness = 1.15) were reached in 10,669 and 8,737 walks, respectively. Each was reached more often than all seven peak phenotypes representing the high-fitness 27^Glu^28^Met^ category (7,497 walks combined). This category included KEM, the global fitness peak, which was reached in only 662 of 100,000 adaptive walks (0.7%), because it is rare (Fig. 3A). Thus, phenotype bias affects not only which transient phenotypes are encountered during evolution but also the peaks that are reached.

**Figure 3.**
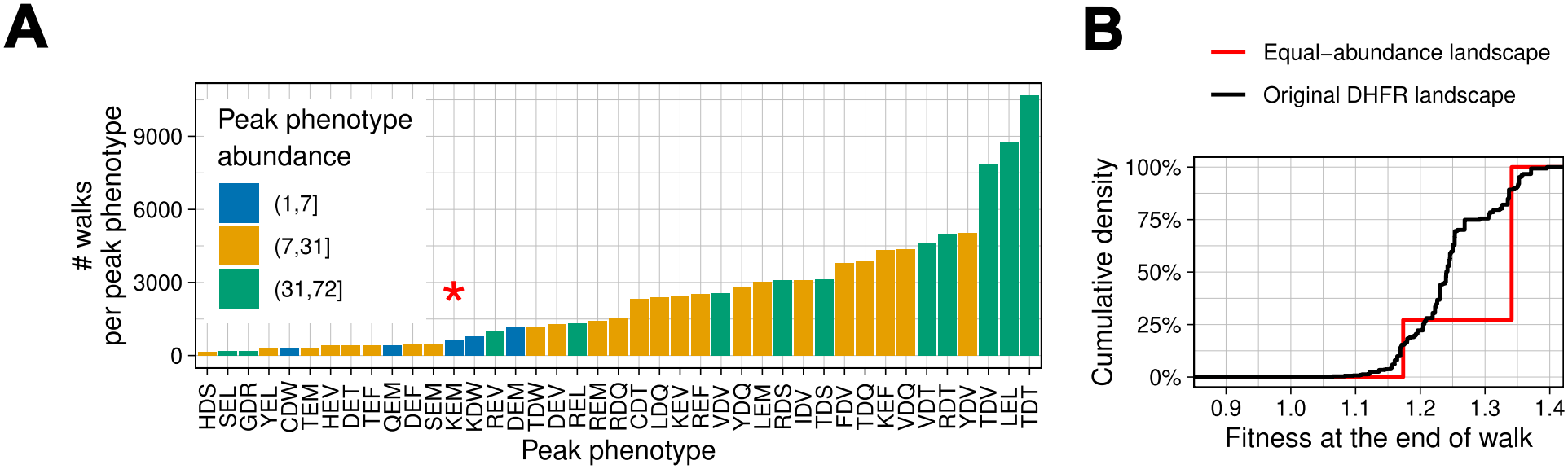
Phenotype abundance biases the outcome of adaptive evolution. **A**, Each bar represents a phenotype corresponding to one or more fitness peaks on the DHFR landscape. The vertical axis shows the number of adaptive walks terminating at each peak phenotype. Bars are colored by phenotype abundance: rare (blue, 1–7 genotypes), intermediate (orange, 8–31), and frequent (green, 32–72). The red asterisk marks KEM, the global fitness peak. **B**, Cumulative distribution of fitness at the end of adaptive walks on the original DHFR landscape (black) and the equal-abundance landscape (red). The two steps in the red curve occur because walks on the equal-abundance landscape terminate at its only two peak phenotypes, KEM and FDV. Walks on this landscape generally reach higher final fitness, indicating that variation in phenotype abundance reduces access to rare, high-fitness phenotypes.

### Phenotype bias impacts evolution both in the presence and absence of selection

Motivated by these observations, we next aimed to disentangle the effect of phenotype abundance and natural selection on a phenotype’s encounter frequency *E_P_* in two complementary analyses. First, we eliminated the influence of selection altogether by assigning equal fitness to all genotypes while preserving the original genotype–phenotype map. In this equal-fitness landscape, we studied 10^5^ adaptive walks starting from the same genotypes as in the previous section. We found that *E_P_* closely tracked phenotype abundance (Spearman’s ρ= 0.969, S = 2603654, p < 2.2 × 10^-16^), and frequent phenotypes (n ≥32) were eight times more likely to be encountered than rare phenotypes (n<8) (Fig. 2C; fold difference = 7.6 [95% CI: 7.0–8.2]; Wilcoxon test W = 11792, p = 2.28×10^-36^). As expected, the phenotypes with the highest abundance had the highest *E_P_* (from 11,475 to 13,753 walks). Thus, in the absence of selection, abundance determines even more strongly which phenotypes are encountered.

In a second analysis, we asked how fitness would affect *E_P_* if all phenotypes were encoded by the same number of genotypes. To this end, we removed variation in phenotype abundance by constructing an equal-abundance landscape – effectively the fitness landscape at the amino acid sequence level. In this landscape, each of the 800 phenotypes occupies exactly one location, and fitness is defined as the average fitness of synonymous genotypes encoding that phenotype. We again performed 10^5^ adaptive walks on this landscape, and found that *E_P_* increased strongly with mean fitness (Fig. 2F, ρ= 0.895, S = 7852311, p < 2.2e-16) but was unrelated to abundance in the original genotype–phenotype map (Fig. 2E, Spearman’s ρ= -0.0077, S = 75189623, p = 0.832). In contrast to the original landscape, seven 27^Glu^28^Met^ phenotypes ranked among the most frequently encountered. The global peak phenotype KEM was reached in 72% of walks, 100 times more than in the original landscape (Fig. 3A). On the equal-abundance landscape, populations also reached significantly higher final fitness than on the original landscape (mean ± s.d. = 1.30 ± 0.07 versus 1.25 ± 0.07; Wilcoxon rank-sum test, p < 2.2 × 10^-16^, W = 6.92 × 10^9^) (Fig. 3B). Thus, if all phenotypes had equal abundance, evolutionary outcomes would be more strongly associated with fitness, highlighting again that unequal phenotype abundance reduces the probability of reaching rare high-fitness phenotypes.

### Phenotype bias can overpower selection

The influence of phenotype abundance can be extremely strong, even when contravened by selection. For example, genotypes of the abundant phenotype LEL (n_LEL_=72) were visited 20,691 times, whereas genotypes of the rare phenotype MEM (n_MEM_=2) were visited only 35 times. Thus, LEL was visited 591 times as often as MEM, even though MEM had 10% higher fitness (mean ± s.d. = 1.29 ± 0.01 for MEM vs. 1.16 ± 0.09 for LEL) (Fig. S4). Observations like this raise the question whether phenotype bias can overpower selection. Conversely, how strong must selection be to overcome the phenotype bias caused by phenotype abundance?

To address these questions, we first developed a simple one-step model that quantifies *E_P_* for adaptive walks consisting of only a single mutational step (Fig. 4A, Supplementary Text, Eqs. S1 and S7). Suppose that a starting phenotype *I* can mutate into either a frequent phenotype *F* or a rare phenotype *R*. If *m_F_* mutations produce *F,* whereas *m_R_* mutations produce *R*, and all mutations occur at the same rate and have the same fitness effect, then it is easy to see that *E_F_/E_R_* = *m_F_/m_R_* (Supplementary Text, Eq. S7). Thus, in the absence of fitness differences, encounter frequency is proportional to the number of one-step mutational paths leading to each phenotype.

**Figure 4.**
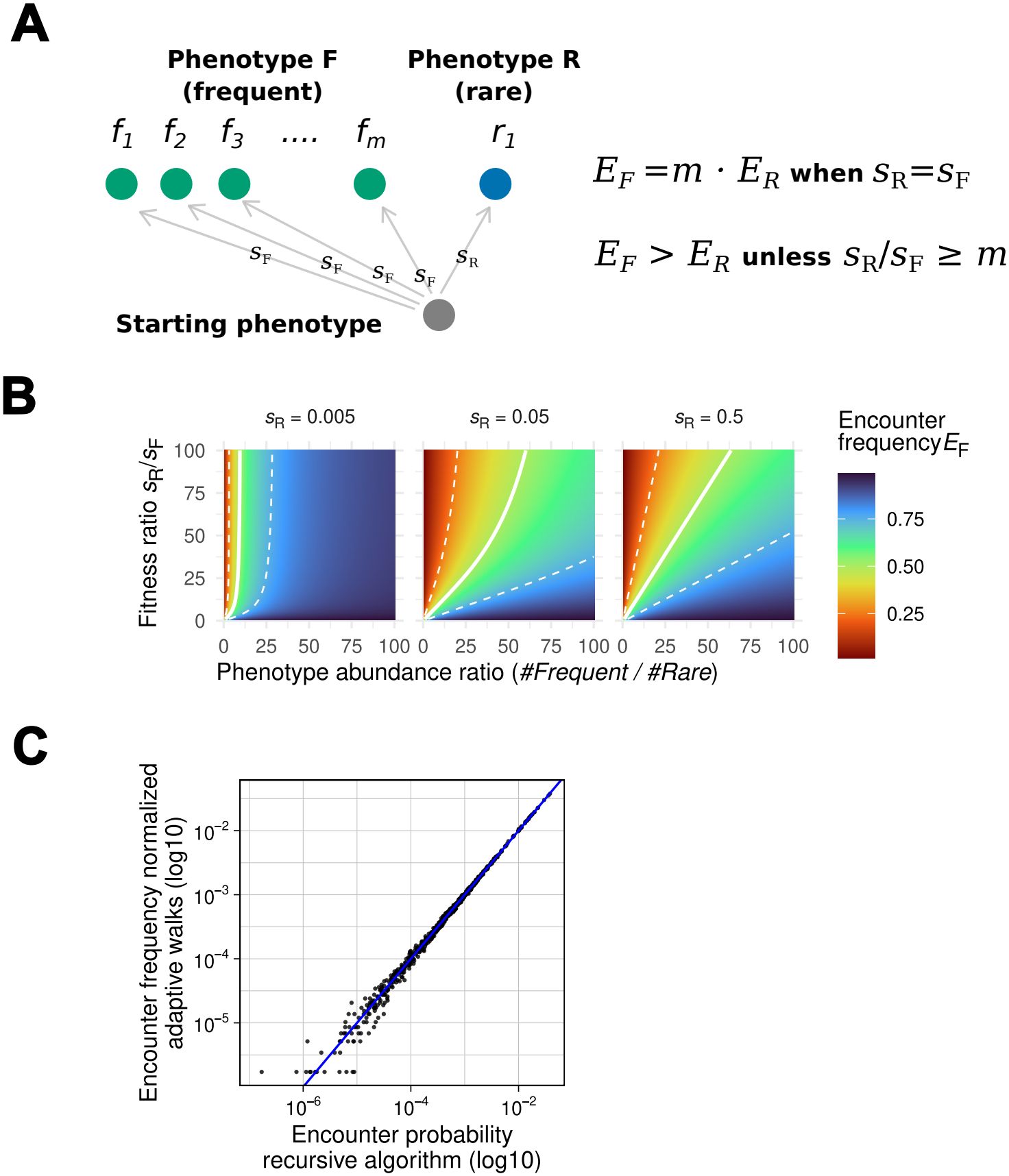
Phenotype bias in a simple one-step model and in multistep adaptive walks. **A. A simple one-step model of adaptation**. From a starting phenotype (bottom, grey circle), a frequent phenotype *F* can be reached through *m* paths of a single mutation each (*f_1_*, . . . , *f_m_*), whereas a rare phenotype *R* can be reached through only one such path (*r_1_*). The mutations leading to *F* and *R* have selection coefficients *s_F_* and *s_R_*. If all mutations occur at the same rate and *s_F_* = *s_R_*, this one-step process is *m* times more likely to discover phenotype *F* than phenotype *R*. **B. Encounter frequency of a frequent phenotype in the one-step model** at different phenotype abundance and fitness ratios. Each heatmap shows the encounter frequency *E_F_* of the frequent phenotype, calculated from Kimura fixation probabilities (Methods; Supplementary Text). The horizontal axis shows the abundance ratio of the frequent to the rare phenotype, and the vertical axis shows the ratio of their selection coefficients, *s_R_*/*s_F_*. The three panels show three selection coefficients of the rare phenotype, *s_R_*= 0.005, 0.05, and 0.5, for an effective population size of *N_e_*= 1,000. The solid white contour marks equal encounter frequencies (*E_F_* = *E_R_* = 0.5); dashed contours mark *E_F_* = 0.25 and 0.75. Colors indicate *E_F_*, from 0 (dark red) to 1 (dark blue). C. **Agreement between the recursive model and adaptive-walk simulations**. Each circle represents one of the 756 phenotypes visited in the simulations. The remaining (not visited) 44 phenotypes comprise 35 nonfunctional starting phenotypes that cannot be reached by any fitness-increasing step, and 9 phenotypes with a very small predicted probability of being visited that were never reached in the simulations. The horizontal axis shows the expected number of visits to the genotypes encoding each phenotype, predicted by the recursive algorithm, and the vertical axis shows the number of such visits observed in 10^5^ adaptive walks; both are normalized to sum to one and shown on logarithmic scales. The blue line indicates equality. Predicted and observed values are strongly correlated (Spearman’s *ρ* = 0.999, *n* = 756).

When the two phenotypes differ in fitness, one can show that selection can overcome this difference in phenotype bias only when *s_R_/s_F_ ≥ m_F_/m_R_* (Supplementary Text, Eq. S9), where *s* is the relative fitness of a new genotype compared to the starting genotype, and *m* is the number of possible mutational paths leading to the corresponding phenotype. When this condition is not met, a frequent phenotype is more likely to be encountered during adaptive evolution. Notably, a numerical analysis shows that this holds over a wide range of phenotype abundances and fitness differences, even if the rare phenotype has a manifold advantage in fitness (*s*_R_>*>s*_F_) (Figs. 4B and S5).

Next, we asked whether these general observations from the one-step model also apply to the DHFR landscape, in which adaptive walks involve multiple mutation-fixation steps (6 ± 3 steps, median ± IQR). To this end, we extended the model to longer mutational paths using a recursive algorithm that computes *E_P_* across all paths while accounting for genotype fitness (Supplementary Text, Eqs. S12–S15). Encounter frequencies predicted by this recursive model are in excellent agreement with those observed during adaptive walks (Fig. 4C, Spearman’s ρ = 0.999, S = 94798, n = 756, p < 2.2e-16). Thus, the one-step model, applied recursively, is sufficient to explain the outcome of arbitrarily long adaptive walks.

A key difference of longer adaptive walks is that the effects of phenotype bias can accumulate along multiple mutation-fixation steps, such that differences in *E_P_* can become much larger than the differences in the number of mutational paths at any single step (Supplementary Text, Eqs. S12– S13). For instance, although LEL has only 28-fold more incoming single-step mutations than MEM (850 versus 30), is visited 591-fold more often during adaptive walks, consistent with the 509-fold difference predicted by the recursive model.

In sum, these analyses show that phenotype bias can override selection in a complex landscape when it is stronger than the fold difference in fitness between phenotypes.

### Phenotype bias increases under weak selection

Because the impact of phenotype bias depends on the ratio of selection coefficients to phenotype abundance (Supplementary Text, Eq. S9), this impact should increase as the influence of selection decreases, i.e., as fitness differences between genotypes decrease. This is typically the case during adaptive evolution of a population, which follows a trajectory of diminishing returns^35–37^: As a population’s mean fitness increases, beneficial mutations become rare and confer ever-smaller fitness effects (Fig. 5A and S7).

**Figure 5.**
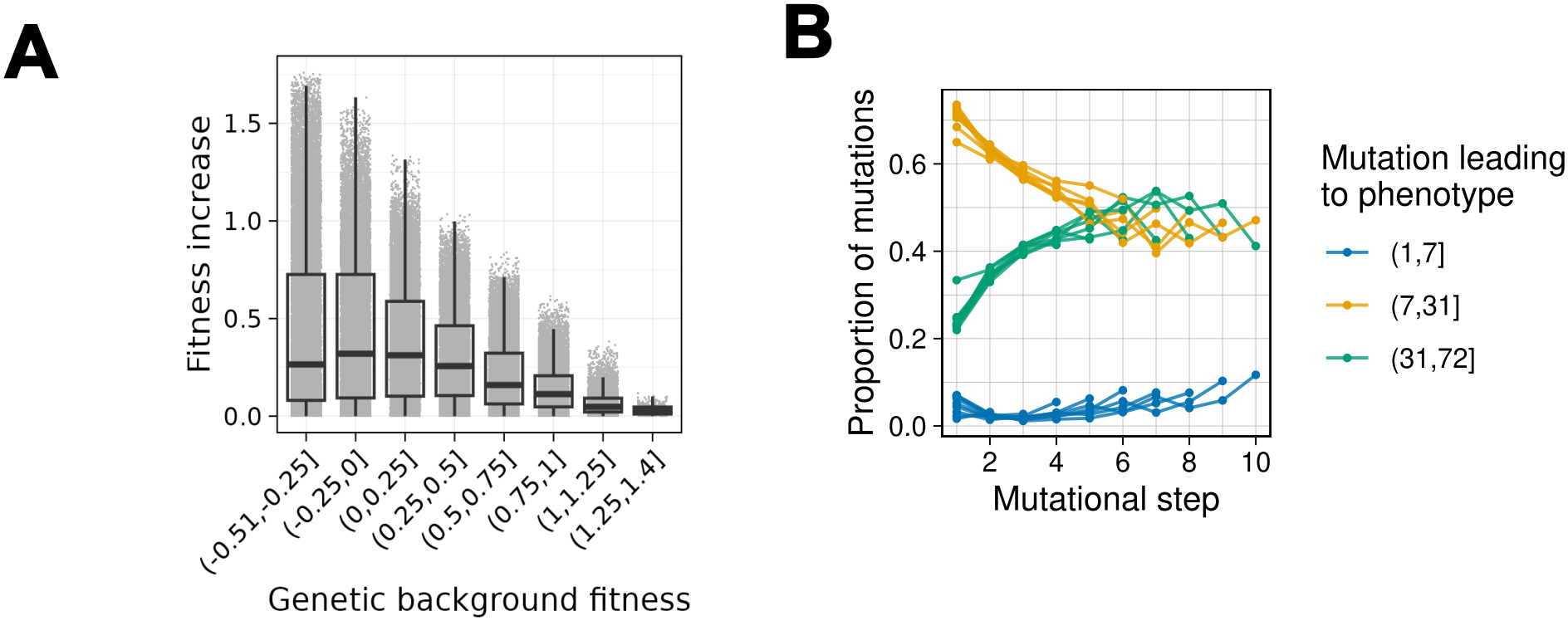
Phenotype bias increases during adaptive evolution. **A. Fitness increase conferred by beneficial mutations on genetic backgrounds of different fitness**. Data points represent all fitness-increasing single-nucleotide mutations in the DHFR landscape, grouped into eight bins of background fitness (horizontal axis). The vertical axis shows the fitness increase caused by each mutation, i.e., the fitness difference between the mutant and its genetic background. As background fitness increases, the fitness increase conferred by beneficial mutations declines, consistent with diminishing returns (34–36). Thick horizontal lines indicate medians, boxes span the interquartile range, and whiskers extend to 1.5 times the interquartile range. **B. Proportion of nonsynonymous mutations leading to rare (blue), intermediate (orange), and frequent (green) phenotypes** at each step of an adaptive walk (horizontal axis). Each line represents all walks of the same total length, pooled from 10^5^ adaptive walks on the DHFR landscape; walks of 2 to 10 steps (98% of all walks) are shown. As walks progress, the share of mutations leading to frequent phenotypes increases.

To find out whether phenotype bias indeed becomes more influential in populations subject to diminishing fitness returns, we classified all nonsynonymous substitutions according to whether they produced rare (< 8 genotypes), intermediate ( ≥8 and <32), or frequent phenotypes (≥ 32). We then quantified how often each class of substitution occurred at successive steps during our 10^5^ adaptive walks (Fig. 5B). Substitutions leading to rare phenotypes remained infrequent throughout adaptation. They accounted for fewer than 12% of nonsynonymous substitutions at any step. By contrast, substitutions generating frequent phenotypes became increasingly common: their share rose from 22% at the beginning of a walk to nearly 50% in the final steps (Fig. 5B). At the same time, substitutions producing intermediate phenotypes declined with each successive step. As a result, by the fourth mutational step of adaptation, substitutions were almost equally likely to produce a frequent or an intermediate phenotype, even though the landscape contains more than four times as many intermediate phenotypes as frequent ones (578 vs. 134).

Thus, as our model predicts (Supplementary Text, Eq. S9 and S10), evolutionary trajectories become increasingly biased toward abundant phenotypes as beneficial mutations confer progressively smaller fitness effects.

### Phenotype bias remains influential under widely varying evolutionary conditions

Although our assumptions of strong selection and weak mutation are justified by existing estimates of *E.coli* effective population sizes (N = 10^8^) and mutation rates (μ=2.2×10^-10^), we also asked how violations of these assumptions would affect the influence of phenotype bias. To this end, we first varied the strength of genetic drift by performing adaptive walks at the smaller population sizes of *N* = 1,000, 100, and 10. We determined the encounter frequency *E_P_* from 10^5^ adaptive walks at each population size. Across all population sizes, *E_P_* remained positively associated with phenotype abundance. That is, adaptive walks preferentially encountered frequent phenotypes (Fig. S8). The magnitude of this association was similar across all population sizes. For example, the estimated fold difference in *E_P_* between frequent and rare phenotypes equals 5.42 [95% CI: 3.33–9.78] for N = 10, 8.86 [4.87–16.8] for N = 100, and 8.17 [4.51–15.1] for N = 1,000.

Second, we studied the influence of higher mutation rates. The assumption of low mutation rates may be violated due to well-documented mutator mutations and stress-induced mutagenesis^38–40^. At higher mutation rates, evolving populations become polymorphic, with multiple coexisting genotypes. Under these conditions, beneficial mutations may compete with one another in a process called clonal interference, slowing fixation and allowing populations to explore a broader range of genotypes^41–43^. We hypothesized that such populations are more likely to find rare phenotypes and are less prone to phenotype bias. To test this hypothesis, we performed individual-based simulations for populations of N = 100, 1,000, and 10,000 haploid individuals. At each population size, we varied the mutation rate (μ) so that the population mutation rate (*Nμ*) equaled 0.01, 0.1, or 1 mutations per generation, corresponding to low, intermediate, and high mutation supply. For each condition, we simulated 1,500 populations evolving for 20,000 generations each.

In these polymorphic populations, we defined *E_P_* as the fraction of populations in which a phenotype *P* reached a frequency of at least 10%. Phenotype bias persists across all population sizes and mutation supplies (Fig. S9). The association between phenotype abundance and *E_P_* is significant even at the highest mutation supply (Nμ=1). Nevertheless, as mutation supply increases, the correlation between phenotype abundance and *E_P_* generally declines, whereas the correlation between fitness and *E_P_* increases (Figs. S9–S10). For example, at N = 100, the Spearman’s correlation with abundance decreases from ρ = 0.220 at Nμ = 0.01 to ρ = 0.096 at Nμ = 1, whereas the correlation with fitness increases from ρ = 0.645 to ρ = 0.783 (Fig. S11).

High mutation supply also allowed populations to reach the rare global peak KEM much more often. For example, depending on population size, genotypes with the peak phenotype KEM reached a frequency of at least 10% in 12–64% of populations at *Nμ* = 1, much higher than the 1–2% in populations at *Nμ* = 0.01, and than the 0.7% of adaptive walks in the SSWM regime (Fig. S12). Thus, increasing mutation supply reduces the impact of phenotype bias on evolution and increases that of fitness. However, it does not eliminate the influence of phenotype bias.

## Discussion

The number of DNA sequences encoding any one amino acid sequence can strongly influence how likely this sequence is to be discovered by evolution, as we showed with an experimentally mapped fitness landscape of *E. coli* DHFR that comprises 800 amino acid sequences, and nearly all 14,884 synonymous genotypes encoding them. Adaptive walks encountered abundant protein phenotypes approximately six times more often than rare phenotypes. This bias affected not only which phenotypes adaptive walks encountered but also where such walks terminated. For example, of 100,000 adaptive walks, only 0.7% reached the global peak phenotype (KEM) with maximal fitness, which is a rare phenotype. Instead, most walks terminated at more abundant but less fit phenotypes. When we artificially removed variation in amino acid sequence abundance, this bias disappeared and 72% of walks reached the global peak KEM. Thus, the bias caused by the genetic code towards abundant amino acid sequence phenotypes space can drive adaptation toward such phenotypes, even when rarer phenotypes confer higher fitness.

This conclusion agrees with previous studies showing that unequal phenotype abundance can bias evolution toward a small subset of abundant phenotypes^5,10,16^. Some of these studies use abstract models, such as Boolean regulatory circuits^13^ or simplified protein-folding maps, in which proteins consist of only two residue types (hydrophobic and polar) and fold on a two-dimensional lattice^3,44^. Other studies represent biological systems more realistically but assign phenotypes computationally, as in RNA sequence-to-structure maps that predict minimum-free-energy secondary structures^8–10^. Only a few pertinent studies rely on experimental data^14,16^. For example, Herrera-Álvarez and colleagues studied phenotype bias by measuring the DNA-binding specificity for 160,000 variants of two steroid-receptor proteins using a fluorescent reporter. Yet studies like this have not measured organismal fitness. They have generally relied on substitutes for empirical fitness measurements, such as randomly assigned fitness values^9,10^, fitness functions based on phenotypic distance^9^, or assumed thresholds of functionality applied to quantitative phenotypes^16^. Without empirical fitness data, the relative strength of phenotype bias and natural selection remain difficult to determine.

The empirical fitness data for our DHFR landscape allowed us to directly compare the influence of phenotype bias with that of natural selection. The phenotypes we studied varied widely in fitness, giving some phenotypes a strong selective advantage over others. Across all our 800 phenotype, fitness did not correlate with phenotype abundance (Spearman’s ρ = 0.04, p = 0.27), allowing us to assess the contribution of each independently. Overall, fitness predicted how often a phenotype is encountered during adaptive evolution more strongly than abundance (Spearman’s ρ = 0.55 versus 0.30), but remarkably, the most frequently encountered phenotypes were not the fittest (Fig. 2A,B). Instead, they generally combined relatively high fitness with moderate-to-high abundance (Fig. S4). Neither high fitness nor high abundance alone was sufficient for a phenotype to be encountered frequently.

A simple analytical model shows how a phenotypic bias can offset a selective disadvantage of an abundant phenotype. The model shows that the number of evolutionary paths leading towards a phenotype and the fitness of this phenotype have opposite effects on the probability that an evolving population encounters this phenotype (Supplementary Text, Eq. S9). In other words, a several-fold increase in a phenotype’s abundance (Fig. S6) can compensate for a several-fold decrease in fitness. This observation supports previous modeling work that predicts how mutational bias and selection jointly influence adaptive outcomes^6^. Other previous work linked the abundance of computationally predicted phenotypes to the evolutionary accessibility of phenotypes. It showed that frequent phenotypes can evolve more often than fitter but rarer phenotypes^10,15^. We extended this analysis to multistep adaptation across a complex empirical fitness landscape, showing that phenotype bias can shape entire evolutionary trajectories under realistic population genetic conditions.

We mostly studied phenotype bias in the strong selection weak mutation regime, which is relevant to *E. coli* populations acquiring antibiotic resistance through mutations in a small region of DHFR^28^. However, the effects of phenotype bias also persisted outside this regime, under widely varying population sizes and mutation rates (Figs. S8-S11). In addition, the importance of phenotype bias also increased during adaptive evolution. The reason is that strongly beneficial mutations become rarer during long-term evolution, making selection less effective at counteracting the bias toward abundant phenotypes (Fig. 5 and Fig. S7). Given the prevalence of weak selection in protein evolution^45^, the consequences of phenotype bias on adaptive evolution may be widespread.

Phenotype bias is not the only bias in the production of genetic variation^6^. Another well-studied bias is mutational bias, that is, differences in the rates of different types of nucleotide change. Mutational bias can shape the amino acid composition of proteins^46,47^ and the identity of adaptive substitutions in nature and in the laboratory^4,48,49^. Moreover, experimentally shifting the mutation spectrum of *E. coli* can change the supply of beneficial mutations and thereby the course of adaptation^50^. Mutational bias and the bias we study differ in their underlying molecular mechanisms. Mutational bias arises from the biochemistry of DNA damage, replication, and repair, and it varies among species and even among strains of the same species^50,51^. In contrast, phenotype bias arises from the redundancy of genetic code itself, which is nearly universal. In our analyses we deliberately excluded mutational bias by assuming that all nucleotide changes occurred at the same rate. This allowed us to study the phenotypic bias caused by the genetic code in isolation. How the two biases interact, and whether they reinforce or oppose each other during evolution, remain exciting questions for future work.

Although we studied only one protein and three variable amino acid positions, phenotype bias may be at least as influential in other proteins, for several reasons. First, variation in phenotype abundance arises from the degeneracy of the genetic code, which is shared across all domains of life. Second, we studied conserved amino acid positions with strong fitness effects, but deep mutational scanning of DHFR^30^ and other proteins^52^ shows that many positions tolerate mutations with little effect on fitness. As our analyses show (Fig. 5 and Fig. S7) weaker selection enhances the influence of phenotype bias. Third and most important, variation in phenotype abundance increases exponentially with the number of variable sites. In our map based on *n*=3 variable sites, phenotype abundance ranges from two to 72 genotypes per phenotype, a 36-fold difference. At *n>3* variable codon positions, this difference could be much greater, with 6*^n^*-fold as an upper bound, because individual amino acids are encoded by up to six codons. Thus, phenotype bias likely becomes much stronger in full-length proteins.

## Methods

### Fitness data

The fitness data we use comes from our previous experimental study^27^, in which we used genome editing to create a library of nearly all (261,382 of 262,144) possible nucleotide combinations at codons 26–28 of the chromosomal *folA* gene of *E. coli*, which encodes DHFR. To measure fitness, we grew the library in six replicate cultures in M9 medium containing 0.4 µg/ml trimethoprim, an antibiotic that inhibits DHFR, determined the frequency of each genotype before and after selection by deep sequencing, and validated our fitness measurements via growth assays of selected genotypes^27,53^.

We expressed the fitness of each genotype as its selection coefficient *s* relative to the wild type genotype (GCCGATCTC), i.e., the difference between the exponential growth rates of the genotype and the wild type. In a population of competing haploid genotypes, the logarithm of the ratio between the numbers of a genotype and the wild type changes linearly with time, with slope *s*^54^. We therefore estimated *s* by fitting a generalized linear model with binomial errors and a logit link (R function glm) to the read counts before and after selection, using the number of generations during selection (3.5) estimated from cell densities^27^. The wild type thus has a fitness of zero, and genotypes that grow faster or slower than the wild type have positive or negative fitness, respectively. We chose this measure because it is a selection coefficient in the sense of population genetic theory^55^ and can be used directly to model adaptive evolution on a fitness landscape. The fitness data is available from Zenodo^56^.

### A genotype–phenotype map based on a suitable subset of the fitness data

We refer to nucleotide sequences as genotypes and to the amino acid sequences they encode as phenotypes. Because the genetic code is degenerate, multiple genotypes encode the same phenotype. We define the abundance of a phenotype as the number of genotypes that encode it.

Only a minority of genotypes in our library are functional (6.9%, 18,029 genotypes), i.e., they have a fitness higher than that of genotypes with two stop codons, whose fitness equals −0.508^27^. In addition, a majority of the functional genotypes (81.0%) encode aspartic acid or glutamic acid at position 27^27^. We focused our analysis here on genotypes that (i) do not include a stop codon and (ii) encode aspartic acid or glutamic acid at position 27. The resulting data set contains 14,853 of the 14,884 (61×4×61) possible genotypes, which encode 800 different amino acid sequences. These genotypes only vary at seven of the nine nucleotide positions we had randomized in the genome, because aspartic acid or glutamic acid at position 27 are encoded only by the four codons GAA, GAC, GAG and GAT.

### The DHFR fitness landscape we analyze and its fitness peaks

We represented the DHFR fitness landscape as a graph in which each vertex is a genotype, and an edge connects two genotypes that differ by a single nucleotide. The resulting graph comprises 14,853 genotypes and 146,960 edges. It forms a single weakly connected component. We constructed this graph with the function graph_from_data_frame of the R package igraph^57^.

We define a fitness peak as a genotype with higher fitness than all of its single-mutant neighbours. In the graph we just defined, a peak is a vertex with no outgoing edges. We identified peaks with the igraph function degree^57^. The DHFR landscape we study here contains 74 peaks, which encode 41 phenotypes.

### Adaptive walks on the DHFR landscape

Except where otherwise mentioned, we modeled evolution on our fitness landscape under the strong-selection weak-mutation (SSWM) regime^31^, in which each beneficial mutation that goes to fixation becomes fixed or goes extinct before the next such mutation arises. We used this regime because mutations in the seven variable nucleotides of our *folA* region are rare. Specifically 7 variable positions times 2.2×10^−10^ mutations per position per generation yields 1.5×10^−9^ mutations per genome per generation^32^. In this regime, a population is monomorphic most of the time, so that evolution can be described as an adaptive walk, in which the population occupies a single genotype and moves to a neighbouring genotype through the fixation of a single mutation, i.e., a substitution. These substitutions can be synonymous or nonsynonymous.

As initial genotypes for adaptive walks, we used the 10% (80/800) of genotypes encoding the least fit phenotypes, i.e., we assumed that a population is not initially well adapted to its antibiotic-containing environment. Position 27 encodes either aspartic acid or glutamic acid, and phenotypes with glutamic acid are on average less fit (mean fitness 0.24 versus 0.44). Choosing initial genotypes with the 80 least fit phenotypes overall would therefore have biased those genotypes towards genotypes encoding glutamic acid (66 of 80 genotypes). To avoid this bias, we chose the 40 least fit genotypes encoding aspartic acid and the 40 least fit genotypes encoding glutamic acid at position 27 as initial genotypes.

In addition, we sampled the initial genotypes in two stages. First, we assigned the same number of adaptive walks to each of the 80 phenotypes encoded by the initial genotypes, so that phenotypes encoded by many genotypes were initially not overrepresented. Second, for each walk we randomly sampled (with replacement) one of the genotypes encoding its starting phenotype, excluding genotypes that are fitness peaks.

To calculate the probability that a new mutation becomes fixed, we used an equation originally derived by Kimura^34^,

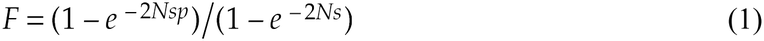

where *s* is the fitness difference between the mutant and the current genotype, *N* is the (effective) population size, and *p* is the initial frequency of the mutant, which we set to 1/*N* to reflect the haploidy of *E. coli*. Kimura’s equation does not prohibit fitness-decreasing substitutions, but at the large effective population size of *E. coli* (*N* = 10^8^)^58^, *N*|*s*| >> 1 even for the smallest fitness differences in our landscape, so that the fixation probability of such substitutions is negligible^34^. At this population size, walks therefore proceeded almost exclusively through fitness-increasing substitutions. For mutations with |s| ≈ 1/N, the fixation probability approaches the value 1/N for neutral substitutions^33,34^.

At each step of an adaptive walk, we calculated the fixation probability of every single-nucleotide mutation available to the current genotype and normalized these values by their sum. We used the resulting probabilities as the parameters of a multinomial distribution, from which we sampled the mutation that becomes fixed next. We repeated this sampling until the walk reached a fitness peak or completed 50 mutation-fixation steps. We performed 10^5^ adaptive walks at *N* = 10^8^.

### Adaptive walks at different population sizes

We also performed 10^5^ adaptive walks each at population sizes of *N* = 1,000, 100, and 10 individuals. For these simulations, we also calculated the fixation probability of every substitution with Kimura’s equation (Eq. 1) for the given population size N, which allows fitness-decreasing substitutions. As for the simulations at N = 10^8^, we terminated each walk when it reached a fitness peak, even though very small populations could in principle leave a peak through a fitness-decreasing substitution.

### Equal-fitness landscape

To remove the influence of selection while preserving the genotype–phenotype map, we constructed a landscape on which the movement of a population does not depend on fitness. On this equal-fitness (neutral) landscape, a population moves from any genotype to each of its single-nucleotide neighbors with equal probability. It is not possible to terminate each walk at a fitness peak, because this landscape has no fitness peaks. We therefore terminated each walk after 50 mutation-fixation steps, the same maximum we had used for simulations on the landscape with unequal fitness. We performed 10^5^ walks from the same starting genotypes as on the DHFR landscape.

### Equal-abundance landscape

To remove the influence of variation in phenotype abundance on adaptive evolution, we collapsed the genotype-based DHFR landscape to the level of phenotypes. In the graph representation of this amino acid sequence landscape, each of the 800 phenotypes is represented by a single vertex, whose fitness is the mean fitness of the genotypes encoding it. Two phenotypes are neighbors (connected by an edge) if they differ by one amino acid. We did not restrict these edges to amino acid changes that can be caused by a single nucleotide mutation, because the number of such changes itself reflects phenotype abundance, and we wanted to remove the influence of phenotype abundance.. Specifically, an amino acid encoded by many codons, such as leucine, can be reached from more amino acids than one encoded by a single codon, such as methionine. Amino acid–sequence landscapes with and without this restriction have both been used in previous work^20^. The resulting landscape comprises 800 phenotypes and 15,383 edges. A peak in this landscape is a phenotype with higher fitness than all its neighbors. The landscape has only two such peaks, the amino acid sequences KEM and FDV. We performed 10^5^ adaptive walks on this landscape following the same rules as on the DHFR landscape and starting from the same 80 phenotypes; here, each step is the substitution of one amino acid.

### Encounter frequency

We define the encounter frequency *E_P_* of a phenotype P as the number of adaptive walks in which P was visited at least once. A walk visits P when it arrives at one of the genotypes encoding P through a nonsynonymous substitution. If the initial genotype of an adaptive walk encoded phenotype P, we did not include it in the calculation of the encounter frequency. We counted a phenotype visited more than once in the same walk, for example after subsequent synonymous substitutions, only once. We calculated *E_P_* from 10^5^ adaptive walks on each landscape.

### Individual-based simulations

To study evolution in polymorphic populations, we performed individual-based forward-time simulations with the Python package simuPOP^59^. Each population consisted of *N* haploid individuals that reproduced asexually in discrete generations. In each generation, mutations arose at rate *µ* per nucleotide, with all nucleotide changes equally likely, and the individuals of the next generation were sampled from the current one with probabilities proportional to their fitness, *e^s^*. Mutations leading to genotypes outside the analyzed set of 14,853 genotypes were assigned a fitness of zero. We used population sizes of *N* = 100, 1,000, and 10,000 and, for each N, set *µ* such that the population mutation rate *Nµ* equaled 0.01, 0.1, or 1. In consequence, the population mutation rate ranged from small values that are characteristic of the SSWM regime (*Nµ<<1*) to large values characteristic of polymorphic populations with standing genetic variation and clonal interference (*Nµ*>>1)^41,43^.

For each combination of *N* and *µ*, we simulated 1,500 populations for 20,000 generations. Each population started from a single genotype, sampled with the same two-stage procedure as the initial genotypes of adaptive walks, and from the 10% of genotypes with lowest fitness. We recorded the frequencies of all genotypes in every generation, except for *N* = 10,000, where we recorded these frequencies every fifth generation.

In these simulations, many genotypes arise by mutation, but most of them remain rare and are soon lost. For this reason we modified our definition of a phenotype’s encounter frequency by introducing a frequency threshold. That is, we define this encounter frequency *E_P_* as the number of populations in which genotypes encoding phenotype *P* reach a frequency of at least 10%.

### Numerical analysis of the one-step model

To study the one-step model (Supplementary Results) across a range of conditions, we considered a frequent phenotype *F* that can be reached through *n* mutations and a rare phenotype *R* that can be reached through a single mutation, and computed the encounter frequency of *F* as *E_F_* = *n*·*p*(*s_F_*) / [*n*·*p*(*s_F_*) + *p*(*s_R_*)], where *p* is Kimura’s fixation probability (Eq. 1). We evaluated *E_F_* for abundance ratios *n* = 1–100 and fitness ratios *s_R_*/*s_F_*= 1–100, for *s_R_* = 0.005, 0.05, 0.5, and 1, and for effective population sizes *N* = 10, 100, 1,000, and 10,000 (Fig. S5). Fig. 4B shows the results for *N* = 1,000.

### Incoming mutational paths

For each phenotype, we counted its incoming single-step mutational paths, i.e., the nonsynonymous, fitness-increasing single-nucleotide mutations in the DHFR landscape that lead to one of the genotypes encoding it. We related this number to phenotype abundance by linear regression of log_10_-transformed values for the 765 phenotypes with at least one incoming path (Fig. S6).

### Statistics

We grouped phenotypes by abundance into rare (fewer than 8 genotypes), intermediate (8–31 genotypes), and frequent phenotypes (32 or more genotypes). We quantified statistical associations between a phenotype’s encounter frequency and its abundance or fitness with Spearman’s rank correlation coefficient *ρ*. To compare encounter frequencies between frequent and rare phenotypes, we used two-sided Wilcoxon rank-sum tests on log_10_-transformed values, as implemented in the R function wilcox.test, and report the estimated difference between the groups, converted back to a fold difference, with its 95% confidence interval. We compared the final fitness of adaptive walks between landscapes with a Wilcoxon rank-sum test. We estimated 95% confidence intervals of Spearman’s *ρ* in individual-based simulations by resampling phenotypes with replacement (2,000 bootstrap samples). We fitted the relationship between a phenotype’s abundance and its number of incoming mutational paths by linear regression on log_10_-transformed data. Trend lines in scatter plots are least-squares linear fits. All analyses were performed in R.

### Software

Landscapes were constructed and analysed in R (version 4.5.2) with the package igraph (version 2.1.4)^57^. Individual-based simulations were performed with simuPOP (version 1.1.10.9) in Python 3.9^59^.

### Use of large language models

We used large language models for help with writing and editing the manuscript and for reviewing and organizing the analysis code. The authors checked all changes and take full responsibility for the content.

## Data availability

Fitness data are available from Zenodo^56^. Simulation results are available at Zenodo (https://doi.org/10.5281/zenodo.25482637).

## Code availability

The analysis and simulation code is available on GitHub (https://github.com/aapsonn/folA_phenotype_bias) and archived at Zenodo (https://doi.org/10.5281/zenodo.25482637).

## References

1. Maynard Smith, J. Natural Selection and the Concept of a Protein Space. Nature 225, 563– 564 (1970).

2. King, J. L. & Jukes, T. H. Non-Darwinian Evolution. Science 164, 788–798 (1969).

3. Li, H., Helling, R., Tang, C. & Wingreen, N. Emergence of Preferred Structures in a Simple Model of Protein Folding. Science 273, 666–669 (1996).

4. Cano, A. V., Rozhoňová, H., Stoltzfus, A., McCandlish, D. M. & Payne, J. L. Mutation bias shapes the spectrum of adaptive substitutions. Proc. Natl. Acad. Sci. 119, e2119720119 (2022).

5. Dingle, K., Ghaddar, F., Šulc, P. & Louis, A. A. Phenotype Bias Determines How Natural RNA Structures Occupy the Morphospace of All Possible Shapes. Mol. Biol. Evol. 39, msab280 (2022).

6. Yampolsky, L. Y. & Stoltzfus, A. Bias in the introduction of variation as an orienting factor in evolution. Evol. Dev. 3, 73–83 (2001).

7. Stoltzfus, A. & Yampolsky, L. Y. Climbing Mount Probable: Mutation as a Cause of Non-randomness in Evolution. J. Hered. 100, 637–647 (2009).

8. Schuster, P., Fontana, W., Stadler, P. F. & Hofacker, I. L. From Sequences to Shapes and Back: A Case Study in RNA Secondary Structures. Proc. Biol. Sci. 255, 279–284 (1994).

9. Greenbury, S. F., Louis, A. A. & Ahnert, S. E. The structure of genotype-phenotype maps makes fitness landscapes navigable. Nat. Ecol. Evol. 6, 1742–1752 (2022).

10. Schaper, S. & Louis, A. A. The Arrival of the Frequent: How Bias in Genotype-Phenotype Maps Can Steer Populations to Local Optima. PLOS ONE 9, e86635 (2014).

11. Wagner, A. Robustness and evolvability: a paradox resolved. Proc. R. Soc. B Biol. Sci. 275, 91–100 (2008).

12. Greenbury, S. F., Johnston, I. G., Louis, A. A. & Ahnert, S. E. A tractable genotype–phenotype map modelling the self-assembly of protein quaternary structure. J. R. Soc. Interface 11, 20140249 (2014).

13. Ciliberti, S., Martin, O. C. & Wagner, A. Innovation and robustness in complex regulatory gene networks. Proc. Natl. Acad. Sci. 104, 13591–13596 (2007).

14. Payne, J. L. & Wagner, A. The Robustness and Evolvability of Transcription Factor Binding Sites. Science 343, 875–877 (2014).

15. Martin, N. S., Camargo, C. Q. & Louis, A. A. Bias in the arrival of variation can dominate over natural selection in Richard Dawkins’s biomorphs. PLOS Comput. Biol. 20, e1011893 (2024).

16. Herrera-Álvarez, S., Patton, J. E. J. & Thornton, J. W. The structure of an ancient genotype-phenotype map shaped the functional evolution of a protein family. bioRxiv 2025.01.28.635160 (2025) doi:10.1101/2025.01.28.635160.

17. Bank, C., Matuszewski, S., Hietpas, R. T. & Jensen, J. D. On the (un)predictability of a large intragenic fitness landscape. Proc. Natl. Acad. Sci. 113, 14085–14090 (2016).

18. Palmer, A. C. et al. Delayed commitment to evolutionary fate in antibiotic resistance fitness landscapes. Nat. Commun. 6, 1–8 (2015).

19. Pokusaeva, V. O. et al. An experimental assay of the interactions of amino acids from orthologous sequences shaping a complex fitness landscape. PLOS Genet. 15, e1008079 (2019).

20. Wu, N. C., Dai, L., Olson, C. A., Lloyd-Smith, J. O. & Sun, R. Adaptation in protein fitness landscapes is facilitated by indirect paths. eLife 5, e16965 (2016).

21. Sarkisyan, K. S. et al. Local fitness landscape of the green fluorescent protein. Nature 533, 397–401 (2016).

22. Weinstein, J. Y. et al. Designed active-site library reveals thousands of functional GFP variants. Nat. Commun. 14, 2890 (2023).

23. Lite, T.-L. V. et al. Uncovering the basis of protein-protein interaction specificity with a combinatorially complete library. eLife 9, e60924 (2020).

24. Metzger, B. P. H., Park, Y., Starr, T. N. & Thornton, J. W. Epistasis facilitates functional evolution in an ancient transcription factor. eLife 12, (2023).

25. Zwart, M. P. et al. Unraveling the causes of adaptive benefits of synonymous mutations in TEM-1 β-lactamase. Heredity 121, 406–421 (2018).

26. Fragata, I. et al. The fitness landscape of the codon space across environments. Heredity 121, 422–437 (2018).

27. Papkou, A., Garcia-Pastor, L., Escudero, J. A. & Wagner, A. A rugged yet easily navigable fitness landscape. Science 382, eadh3860 (2023).

28. Toprak, E. et al. Evolutionary paths to antibiotic resistance under dynamically sustained drug selection. Nat. Genet. 44, 101–105 (2011).

29. Bershtein, S., Choi, J.-M., Bhattacharyya, S., Budnik, B. & Shakhnovich, E. Systems-Level Response to Point Mutations in a Core Metabolic Enzyme Modulates Genotype-Phenotype Relationship. Cell Rep. 11, 645–656 (2015).

30. Thompson, S., Zhang, Y., Ingle, C., Reynolds, K. A. & Kortemme, T. Altered expression of a quality control protease in E. coli reshapes the in vivo mutational landscape of a model enzyme. eLife 9, e53476 (2020).

31. Gillespie, J. H. Some Properties of Finite Populations Experiencing Strong Selection and Weak Mutation. Am. Nat. 121, 691–708 (1983).

32. Lee, H., Popodi, E., Tang, H. & Foster, P. L. Rate and molecular spectrum of spontaneous mutations in the bacterium Escherichia coli as determined by whole-genome sequencing. Proc. Natl. Acad. Sci. U. S. A. 109, E2774–2783 (2012).

33. Kimura, M. On the Probability of Fixation of Mutant Genes in a Population. Genetics 47, 713–719 (1962).

34. Kimura, M. The Neutral Theory of Molecular Evolution. (Cambridge University Press, Cambridge [Cambridgeshire], New York, 1983).

35. Aggeli, D., Li, Y. & Sherlock, G. Changes in the distribution of fitness effects and adaptive mutational spectra following a single first step towards adaptation. Nat. Commun. 12, 5193 (2021).

36. Chou, H.-H., Chiu, H.-C., Delaney, N. F., Segrè, D. & Marx, C. J. Diminishing Returns Epistasis Among Beneficial Mutations Decelerates Adaptation. Science 332, 1190–1192 (2011).

37. Kryazhimskiy, S., Rice, D. P., Jerison, E. R. & Desai, M. M. Global epistasis makes adaptation predictable despite sequence-level stochasticity. Science 344, 1519–1522 (2014).

38. Castañeda-García, A. et al. Specificity and mutagenesis bias of the mycobacterial alternative mismatch repair analyzed by mutation accumulation studies. Sci. Adv. 6, eaay4453 (2020).

39. Sniegowski, P. D., Gerrish, P. J. & Lenski, R. E. Evolution of high mutation rates in experimental populations of E. coli. Nature 387, 703–705 (1997).

40. MacLean, R. C., Torres-Barceló, C. & Moxon, R. Evaluating evolutionary models of stress-induced mutagenesis in bacteria. Nat. Rev. Genet. 14, 221–227 (2013).

41. Gerrish, P. J. & Lenski, R. E. The fate of competing beneficial mutations in an asexual population. Genetica 102–103, 127–144 (1998).

42. Barrick, J. E. & Lenski, R. E. Genome dynamics during experimental evolution. Nat. Rev. Genet. 14, 827–839 (2013).

43. Desai, M. M. & Fisher, D. S. Beneficial mutation selection balance and the effect of linkage on positive selection. Genetics 176, 1759–1798 (2007).

44. Ferrada, E. & Wagner, A. A Comparison of Genotype-Phenotype Maps for RNA and Proteins. Biophys. J. 102, 1916–1925 (2012).

45. Akashi, H., Osada, N. & Ohta, T. Weak Selection and Protein Evolution. Genetics 192, 15– 31 (2012).

46. Sueoka, N. CORRELATION BETWEEN BASE COMPOSITION OF DEOXYRIBONU-CLEIC ACID AND AMINO ACID COMPOSITION OF PROTEIN. Proc. Natl. Acad. Sci. U. S. A. 47, 1141–1149 (1961).

47. Knight, R. D., Freeland, S. J. & Landweber, L. F. A simple model based on mutation and selection explains trends in codon and amino-acid usage and GC composition within and across genomes. Genome Biol. 2, research0010.1–research0010.13 (2001).

48. Stoltzfus, A. & McCandlish, D. M. Mutational Biases Influence Parallel Adaptation. Mol. Biol. Evol. 34, 2163–2172 (2017).

49. Payne, J. L. & Wagner, A. The causes of evolvability and their evolution. Nat. Rev. Genet. 20, 24–38 (2019).

50. Sane, M., Diwan, G. D., Bhat, B. A., Wahl, L. M. & Agashe, D. Shifts in mutation spectra enhance access to beneficial mutations. Proc. Natl. Acad. Sci. U. S. A. 120, e2207355120 (2023).

51. Long, H. et al. Evolutionary determinants of genome-wide nucleotide composition. Nat. Ecol. Evol. 2, 237–240 (2018).

52. Stiffler, M. A., Hekstra, D. R. & Ranganathan, R. Evolvability as a Function of Purifying Selection in TEM-1 β-Lactamase. Cell 160, 882–892 (2015).

53. Papkou, A. Pipeline to analyze amplicon sequence data, version 1. Zenodo 10.5281/zenodo.8229097 (2023).

54. Crow, J. F. & Kimura, M. An Introduction to Population Genetics Theory. (Scientific Publisher (India) ; The Blackburn Press, Jodhpur; New Jersey, 2010).

55. Chevin, L.-M. On measuring selection in experimental evolution. Biol. Lett. 7, 210–213 (2011).

56. Papkou, A. Code to reproduce results and figures, version 1. Zenodo 10.5281/zenodo.8228920 (2023).

57. Csardi, G. & Nepusz, T. The igraph software package for complex network research. Inter-Journal Complex Systems, 1695 (2006).

58. Lynch, M. et al. Genetic drift, selection and the evolution of the mutation rate. Nat. Rev. Genet. 17, 704–714 (2016).

59. Peng, B. & Kimmel, M. simuPOP: a forward-time population genetics simulation environment. Bioinformatics 21, 3686–3687 (2005).

