## Supplemental Data 1 for "Phenotype bias can overpower natural selection during protein evolution"

for


Here, we define and compute the encounter frequency of a phenotype in a given genotype-phenotype map during an adaptive walk in the presence of selection. This quantity describes how likely it is that an evolving population will discover a given phenotype on a genotype-phenotype map.

### One-step evolution

1. As a basic scenario, let us consider a simple genotype-phenotype map. This simple map includes a starting phenotype *I*, and two target phenotypes *F* and *R*. This is a one-to-one map, i.e., each phenotype is represented by exactly one genotype: $i_1$, $f_1$, and $r_1$. Also, in this simple map phenotype *I* can evolve into *F* and *R* via single nucleotide substitutions $i_1 \rightarrow f_1$ and $i_1 \rightarrow r_1$. The mutation rate $\mu$ is the same for both substitutions and, in addition, $N\mu \ll 1$, so that each of these mutations will reach fixation before a new mutation appears that will go to fixation [ref. 1-3].

   In this basic one-step evolution scenario, phenotypes *F* and *R* will originate at rates $p(i_1 \rightarrow f_1)\mu N$ and $p(i_1 \rightarrow r_1)\mu N$, respectively, where $p$ represents Kimura's fixation probability for the corresponding mutations, or:

$$p = \frac{1 - e^{-2s}}{1 - e^{-2N_e s}}. \tag{S1}$$

   By comparing these fixation probabilities, we can estimate how probable it is that phenotype *F* would originate relative to *R*. We define this probability $E$ as the **encounter frequency** of the phenotype (in this one-step model, $E$ is the probability that the next substitution leads to a given phenotype):

$$E_F = \frac{p(i_1 \rightarrow f_1)\mu N}{p(i_1 \rightarrow f_1)\mu N + p(i_1 \rightarrow r_1)\mu N} = \frac{p(i_1 \rightarrow f_1)}{p(i_1 \rightarrow f_1) + p(i_1 \rightarrow r_1)} \tag{S2}$$

   And consequently, $E_R = 1 - E_F$.

   As shown in Eq. S2, when the effective mutation rate $\mu N$ is equal for all mutations, $E$ is equivalent to the normalized fixation probability. If the fitness effects of mutations, $s_{f1}$ and $s_{r1}$, are equal, then $p(i_1 \rightarrow f_1) = p(i_1 \rightarrow r_1)$, and $E_F = E_R = 0.5$. However, if their fitness effects differ, the relationship between $E_F$ and $E_R$ depends on the relative fixation probabilities $p(i_1 \rightarrow f_1)/p(i_1 \rightarrow r_1)$. In general, this relationship would be proportional to $s_{f1}/s_{r1}$. For weak selection and large populations size, we can use the approximation $p \approx 2s$ given that $Ns \gg 1$, [ref. 4, 5]. Thus,

$$E_F = \frac{2s_{f1}}{2s_{f1} + 2s_{r1}} = \frac{s_{f1}}{s_{f1} + s_{r1}}, \tag{S3}$$

and the ratio of encounter frequencies becomes

$$\frac{E_F}{E_R} = \frac{s_{f1}}{s_{r1}} \tag{S4}$$

2. Let us consider a genotype-phenotype map with unequal phenotype abundance, where phenotype $F$ is represented by two genotypes, $f_1$ and $f_2$. Phenotypes $I$ and $R$ are still encoded by one genotype each, as in the first scenario. Genotype $f_2$ can arise via the mutation $i_1 \to f_2$, which has the same mutation rate $\mu$ as $i_1 \to f_1$ and $i_1 \to r_1$. In this map, the encounter frequency of $F$ is the sum of probabilities of all mutations leading to it, normalised by the total sum for all phenotypes:

$$E_F = \frac{p(i_1 \to f_1) + p(i_1 \to f_2)}{p(i_1 \to f_1) + p(i_1 \to f_2) + p(i_1 \to r_1)} \tag{S5}$$

Using the approximation for fixation probability $p \approx 2s$, we get:

$$E_F = \frac{s_{f1} + s_{f2}}{s_{f1} + s_{f2} + s_{r1}} \quad \text{and} \quad \frac{E_F}{E_R} = \frac{s_{f1} + s_{f2}}{s_{r1}} \tag{S6}$$

So, if $s_{f1} = s_{f2} = s_{r1}$, the encounter frequency of phenotype $F$ is twice that of $R$ ($E_F = 2E_R$) simply due to the difference in the number of mutational paths leading to each phenotype. In fact, it is easy to see that phenotype $F$ will be more likely to evolve than phenotype $R$ unless $s_{r1} \geq s_{f1} + s_{f2}$.

3. More generally, suppose phenotype $F$ has $m_F$ genotypes $(f_1, f_2, \ldots, f_{m_F})$ and $m_F$ corresponding mutational paths leading to it $(p(i_1 \to f_1), p(i_1 \to f_2), ..., p(i_1 \to f_{m_F}))$, and phenotype $R$ has $m_R$ genotypes and incoming paths. We assume that $s_{f1} = s_{f2} = \cdots = s_{f_{m_F}} = s_F$, that $s_{r1} = s_{r2} = \cdots = s_{r_{m_R}} = s_R$, and that $\mu_{f1} = \mu_{f2} = \cdots = \mu_{f_{m_F}} = \mu_{r1} = \mu_{r2} = \cdots = \mu_{r_{m_R}}$. Under these assumptions the encounter frequency of phenotype $F$ equals

$$E_F = \frac{\sum_{j=1}^{m_F} p(i_1 \to f_j)}{\sum_{j=1}^{m_F} p(i_1 \to f_j) \; + \; \sum_{k=1}^{m_R} p(i_1 \to r_k)}. \tag{S7}$$

The condition for equal encounter frequency for phenotype $F$ and $R$ is:

$$E_F = E_R \implies \sum_{j=1}^{m_F} p(i_1 \to f_j) = \sum_{k=1}^{m_R} p(i_1 \to r_k) \tag{S8}$$

Using the approximation $p \approx 2s$, this simplifies to:

$$\frac{s_R}{s_F} = \frac{m_F}{m_R} \tag{S9}$$

In other words, phenotype $R$ would need a fitness effect $m_F/m_R$ times larger than that of phenotype $F$ to have an equal encounter frequencies $E$. Although Eq. S9 relies on the approximation $p \approx 2s$, the exact condition obtained from Kimura's fixation probability is

$$\frac{p(s_R)}{p(s_F)} = \frac{m_F}{m_R}. \tag{S10}$$

Because the fixation probability increases monotonically but nonlinearily with $s$, the fitness ratio required for equal encounter frequency is approximately proportional to or greater than $m_F/m_R$ across a wide parameter range examined in numerical simulations (Figs. 4B and S5).

4. The encounter frequency calculation for one-step evolution can be extended to multiple target phenotypes, each encoded by a different number of genotypes. Let $G$ be the set of all genotypes that can be reached from the starting genotype $i_1$ by a single mutation (all mutation rates are still equal), and let $X$ be a subset of genotypes representing a phenotype of interest. Then the encounter frequency of phenotype $X$ equals

$$E_X = \frac{\sum\limits_{g \in X} p(i_1 \to g)}{\sum\limits_{h \in G} p(i_1 \to h)}, \tag{S11}$$

where the sum in the denominator runs over all genotypes (regardless of which phenotype they encode). As before, $p(i_1 \to g)$ is Kimura's fixation probability for the mutation from $i_1$ to genotype $g$, which is determined by the fitness effect $s_g$ and the effective population size $N_e$.

### Multistep evolution on a genotype-phenotype map

To calculate phenotype encounter frequencies on more complex genotype–phenotype maps, we need to take into account two complications. First, multiple mutational paths can lead to the same genotype, even if they start from different initial genotypes. We therefore need to sum over all possible mutations leading to a given genotype. Second, mutational paths may consist of multiple steps. Thus, the contribution of a particular step depends on the encounter frequency of the preceding genotype, which leads to a recursive definition of encounter frequencies.

Let $\mathcal{N}(k)$ denote the set of mutational neighbours of genotype $k$, and let $p(k \to j)$ be Kimura's fixation probability for the mutation from $k$ to $j$ (as in Eq. S1). Assuming, as before, that all mutation rates are equal, the probability that the next fixation from $k$ is the step $k \to j$ is proportional to $p(k \to j)$ and can be written as a locally normalized fixation probability

$$p_{\text{norm}}(k \to j) = \frac{p(k \to j)}{\sum\limits_{m \in \mathcal{N}(k)} p(k \to m)}. \tag{S12}$$

The encounter frequency $E_{f_i}$ of genotype $f_i$ can then be calculated recursively as

$$E_{f_i} = \sum_{k \to f_i} E_k \, p_{\text{norm}}(k \to f_i), \tag{S13}$$

where the sum runs over all genotypes $k$ that can mutate to $f_i$, and $E_k$ is the encounter frequency of the precursor genotype $k$. (We use $E$ with a lower case index to indicate encounter frequencies of genotypes, e.g., $E_i$, to distinguish them from phenotype encounter frequencies of phenotypes, e.g., $E_P$, with an upper case index ). In other words, the encounter frequency for a genotype–phenotype map is obtained by a recursion in which the encounter frequencies of some genotypes serve as intermediate quantities for calculating the probabilities of other genotypes.

Because the same genotype can be a precursor for multiple genotypes, we implement this recursion using a dynamic programming algorithm that reuses encounter frequencies of intermediate genotypes. In this algorithm, we represent the genotype–phenotype map as a graph in which vertices correspond to genotypes and edges correspond to single nucleotide substitutions. As in the strong selection weak mutation (SSWM) regime, edges are directed from lower-fitness to higher-fitness genotypes, and we only allow fitness-increasing mutations (no neutral or deleterious steps). This restriction implies that the graph is a directed acyclic graph (DAG), i.e., it contains no cycles, so each genotype is visited at most once by an adaptive walk. In consequence, the recursion is well defined.

When the recursion relationship has been applied to all genotypes in the graph, the expected encounter frequency of each phenotype $X$ can be obtained by summing the encounter frequencies of the genotypes that encode it:

$$E_X = \sum_{g \in X} E_g. \tag{S14}$$

If we additionally normalize expected encounter frequency so that they sums to one, then

$$\widetilde{E}_X = \frac{E_X}{\sum\limits_{Y} E_Y}. \tag{S15}$$

---

The following pseudocode describes an algorithm implementing this recursion.

**Algorithm: Calculating the encounter frequency of each genotype in a genotype-phenotype map**

// initialize values

**for** $g \in \text{Genotypes}:$

$$E(g) = \begin{cases} 1/|\text{Origin}|, & g \in \text{Origin}, \\ 0, & \text{otherwise}, \end{cases}$$

// recursion

**for** $k \in \text{Genotypes in topological order}:$

$$Z_k = \sum_{m \in \mathcal{N}(k)} p(k \to m) \quad \text{// calculate denominator for normalization}$$

**if** $Z_k = 0$ then continue // skip peak genotypes

**for** $j \in \mathcal{N}(k):$

$$p_{\text{norm}}(k \to j) = \frac{p(k \to j)}{Z_k} \quad \text{// normalize fixation probabilities}$$

$$E(j) \leftarrow E(j) + E(k)\, p_{\text{norm}}(k \to j) \quad \text{// update encounter frequency}$$

---

### References


1. Gillespie, John H. 'Some Properties of Finite Populations Experiencing Strong Selection and Weak Mutation'. *The American Naturalist* 121, no. 5 (1983): 691–708.

2. Stoltzfus, Arlin, and Lev Y. Yampolsky. 'Climbing Mount Probable: Mutation as a Cause of Nonrandomness in Evolution'. *Journal of Heredity* 100, no. 5 (2009): 637–47. https://doi.org/10.1093/jhered/esp048.

3. McCandlish, David M., and Arlin Stoltzfus. 'Modeling Evolution Using the Probability of Fixation: History and Implications'. *The Quarterly Review of Biology* 89, no. 3 (2014): 225–52. https://doi.org/10.1086/677571.

4. Haldane, J. B. S. 'A Mathematical Theory of Natural and Artificial Selection, Part V: Selection and Mutation'. *Mathematical Proceedings of the Cambridge Philosophical Society* 23, no. 7 (1927): 838–44. https://doi.org/10.1017/S0305004100015644.

5. Kimura, Motoo. 'On the Probability of Fixation of Mutant Genes in a Population'. *Genetics* 47, no. 6 (1962): 713–19. https://doi.org/10.1093/genetics/47.6.713.

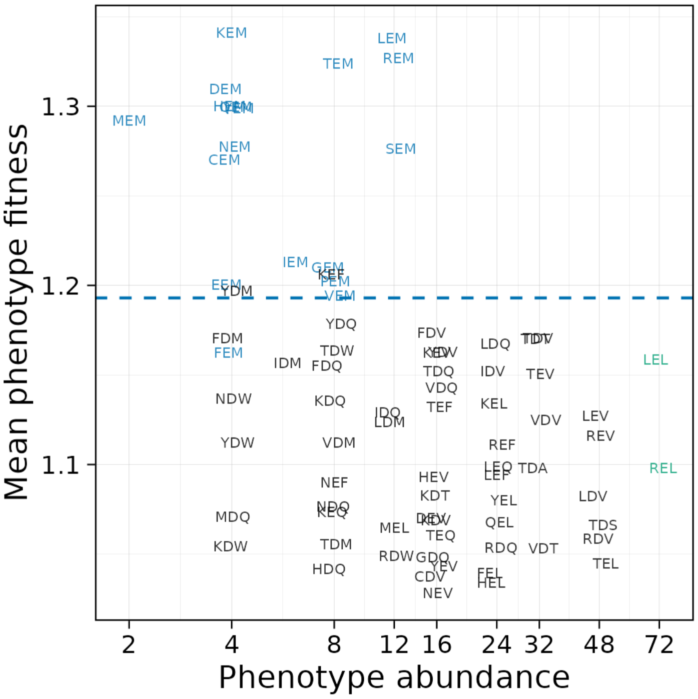


**Figure S1. Phenotype abundance among the 10% highest-fitness DHFR phenotypes.**

The plot shows an expanded view of the 80 highest-fitness phenotypes from Fig. 1D. The horizontal axis shows phenotype abundance, defined as the number of genotypes encoding each phenotype, and the vertical axis shows mean phenotype fitness. Each three-letter label represents one phenotype and is slightly jittered horizontally to improve visibility. Phenotypes with 27Glu-28Met are shown in blue, and maximally abundant phenotypes (abundance = 72) are shown in green. The horizontal blue dashed line marks fitness = 1.19, separating the 20 highest-fitness phenotypes from the remaining phenotypes. Within the top 10% of highest fitness phenotypes, high fitness phenotypes generally have lower abundance.

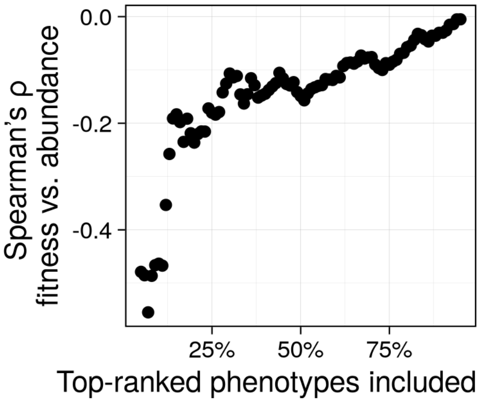


**Figure S2. Association between phenotype fitness and abundance across fitness cutoffs.**

Phenotypes were ranked from highest to lowest mean fitness. Each point shows Spearman’s $\rho$ between phenotype fitness and abundance after including the indicated percentage of top-ranked phenotypes. Negative values indicate that higher-fitness phenotypes tend to have lower abundance. The relationship between fitness and abundance for all 800 phenotypes is shown in Fig. 1D.

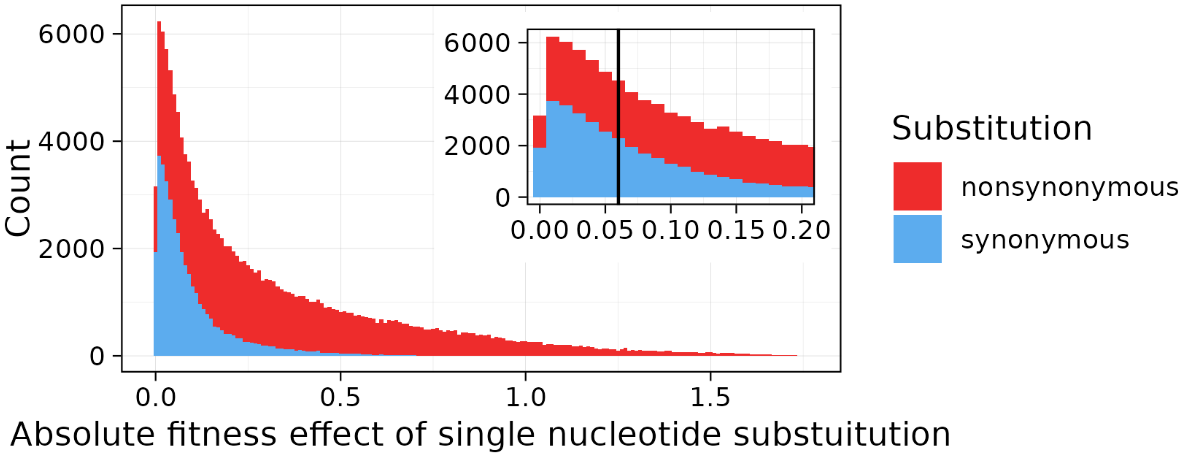


**Figure S3. Absolute fitness effect of synonymous and nonsynonymous mutations in the DHFR fitness landscape.** Distribution of absolute fitness effects of single nucleotide mutations in the DHFR fitness landscape. Red bars represent mutations resulting in an amino acid change (n=108,345) and blue bars represent those resulting in no change (n=38,615). The vertical line in the inset (note the different x-axis scale) shows the median fitness effect of synonymous substitutions (0.06).

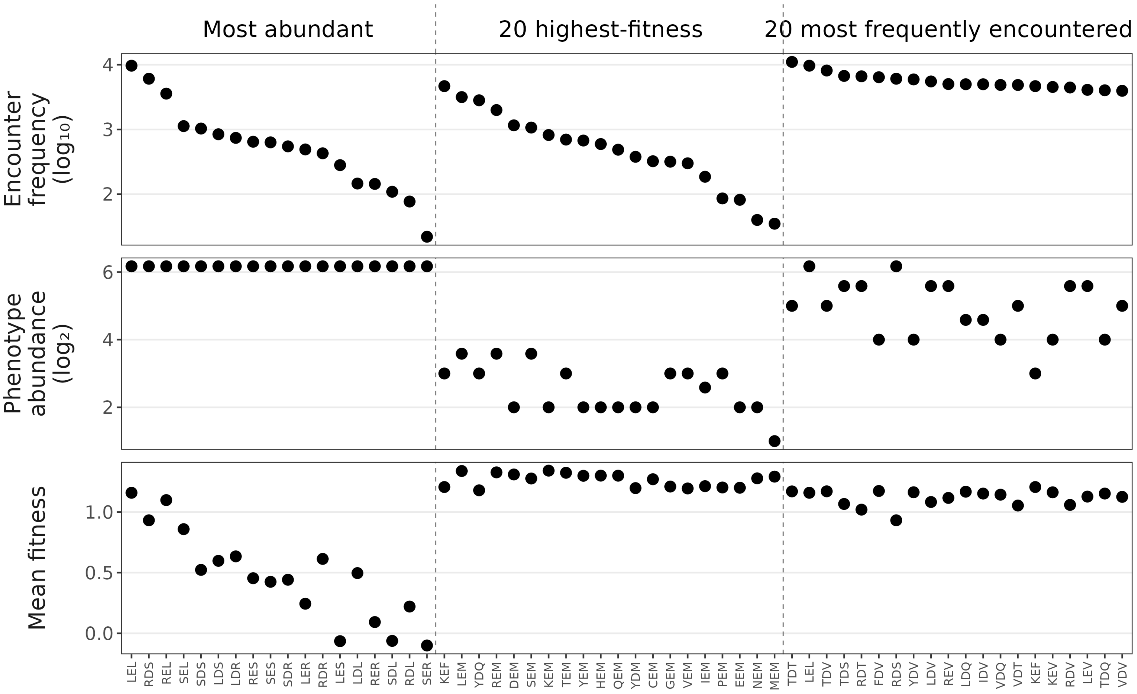


**Figure S4. Abundance and fitness of the most abundant, highest-fitness, and most frequently encountered phenotypes.** The nine panels are organized in three columns that show data from the 18 maximally abundant phenotypes (left column, abundance = 72), the 20 highest-fitness phenotypes (middle column), and the 20 most frequently encountered phenotypes (right column). Within each column, phenotypes are ordered from left to right by decreasing encounter frequency. Rows show encounter frequency ($\log_{10}$-transformed, upper row), phenotype abundance ($\log_2$-transformed , middle row), and mean phenotype fitness (lower row). Phenotypes in different columns can overlap, such that some phenotypes (KEF, LEL, and RDS) appear in more than one column. Frequently encountered phenotypes generally combine high abundance with high, but not maximal, fitness.

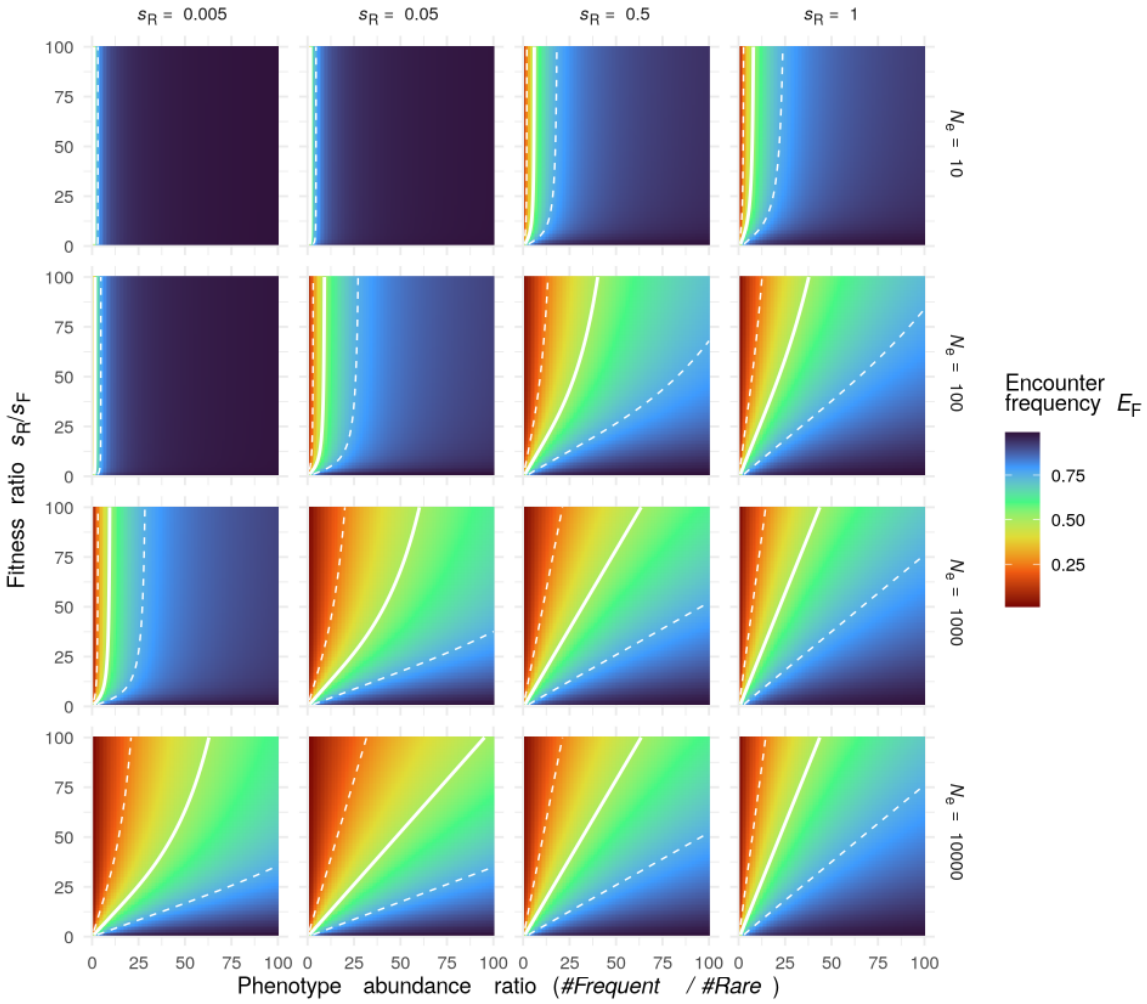



**Figure S5. Encounter frequency of a frequent phenotype in the one-step model under different evolutionary conditions.** Each heatmap shows the encounter frequency $E_F$ of the more frequent among two phenotypes, calculated from Kimura fixation probabilities (Methods; Supplementary Text). The horizontal axis shows the abundance ratio of the frequent to the rare phenotype, and the vertical axis shows the ratio of their selection coefficients, $s_R/s_F$. The panels are organized into four vertical columns corresponding to four selection coefficients of the rare phenotype, $s_R$ = 0.005, 0.05, 0.5, and 1. The four rows of panels indicate data for four effective population sizes, $N_e$ = 10, 100, 1,000, and 10,000. The solid white contour marks equal encounter frequencies ($E_F = E_R = 0.5$); dashed contours mark $E_F$ = 0.25 and 0.75. Colors indicate $E_F$, from 0 (dark red) to 1 (dark blue).

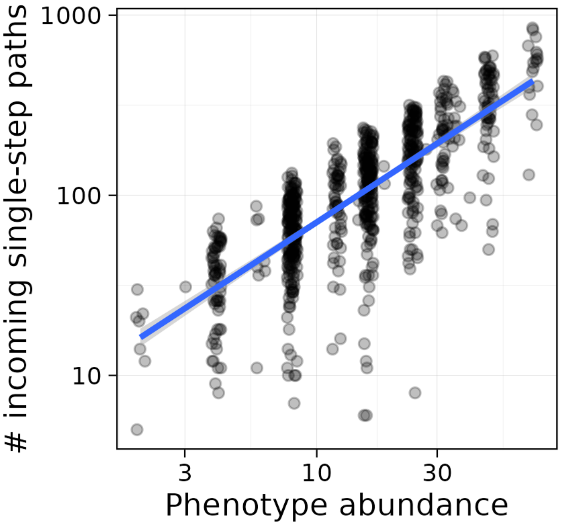


**Figure S6. The number of incoming single-step mutational paths increases with phenotype abundance.** Each circle represents data from one of the 765 phenotypes with at least one incoming path. Phenotype abundance is the number of genotypes encoding the phenotype, and incoming paths are the nonsynonymous, fitness-increasing single-nucleotide mutations in the DHFR landscape that lead to one of these genotypes. Both axes have a logarithmic scale. The blue line shows a log–log linear regression, i.e., $\log_{10}(\text{incoming paths})=0.935+0.916\times\log_{10}(\text{phenotype abundance})$. The fitted slope of 0.916 (SE = 0.028, $t_{763} = 33.0$, $P < 2.2 \times 10^{-16}$, $R^2 = 0.588$) indicates an approximately log-linear relationship.

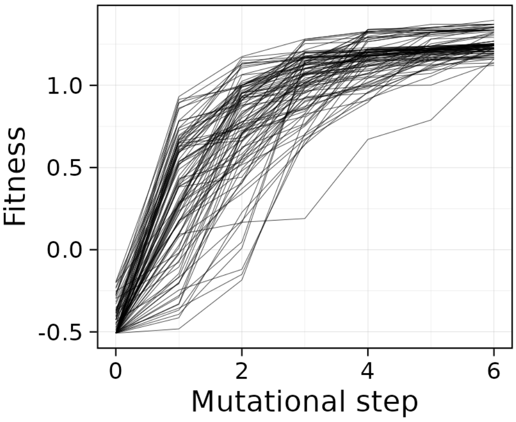



**Figure S7. Fitness changes along adaptive walks.** Gray lines show changes in fitness for 100 randomly chosen adaptive walks on the DHFR landscape. The selected walks are six mutation-fixation steps long, equal to the median walk length. The vertical axis shows fitness after each mutational step. The horizontal axis shows the order of mutations during adaptive walks, where 0 corresponds to the starting genotype, and 6 corresponds to the last genotype in the walk. For most walks, the first two mutations cause the largest fitness gains.

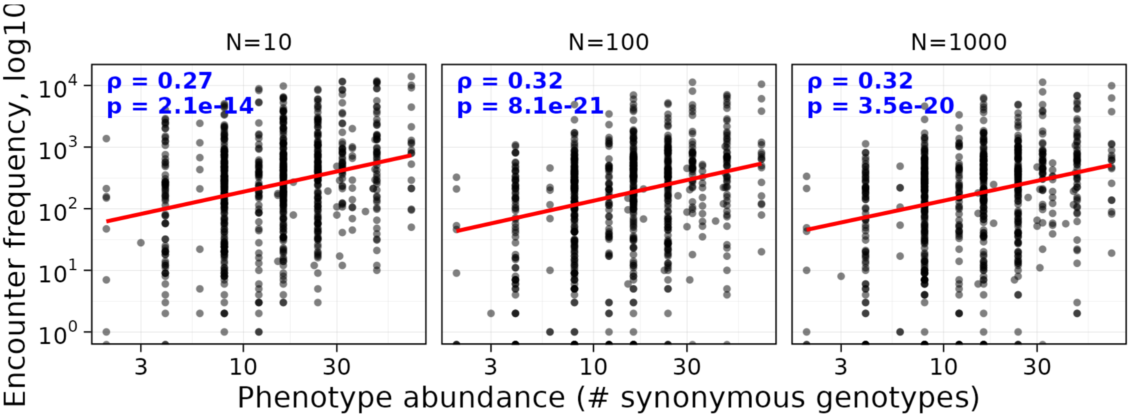


**Figure S8. Phenotype abundance predicts encounter frequency across population sizes.** From left to right, the panels show results from adaptive walks on the DHFR landscape for population sizes $N = 10$, 100, and 1,000, respectively. Each circle represents one phenotype; the horizontal axis shows phenotype abundance, and the vertical axis shows encounter frequency, estimated from $10^5$ adaptive walks. Both axes are logarithmic. Red lines are least-squares linear regression lines on the logarithmic scales. Phenotypes that were never encountered are shown at the bottom edge of each panel and are not included in the regression analysis. Each panel also shows Spearman’s rank correlation coefficient $\rho$, computed over all 800 phenotypes, and the P-value of a test of the null hypothesis that $\rho = 0$. Encounter frequency increases with phenotype abundance at all tested population sizes, indicating that phenotype bias persists under strong genetic drift.

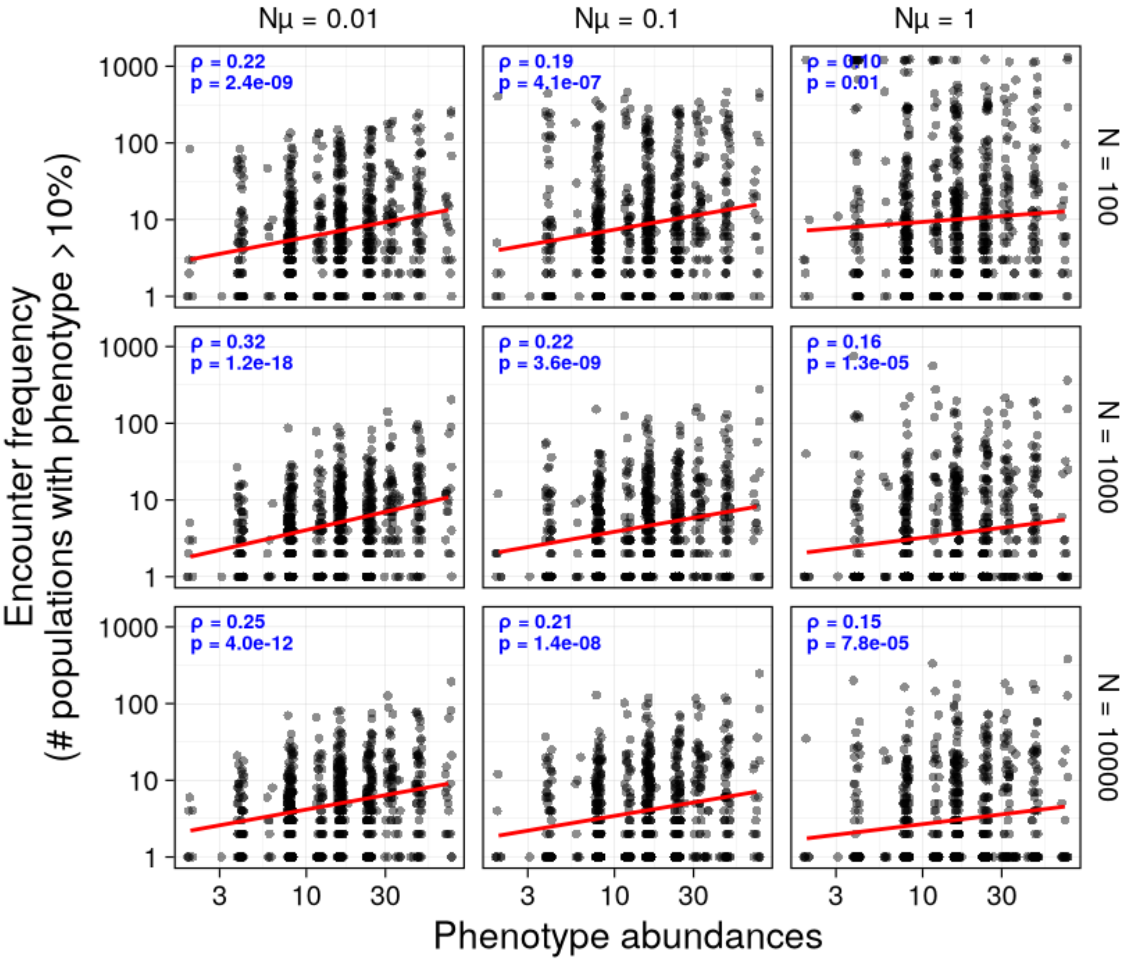


**Figure S9. Phenotype encounter frequency across population sizes and population mutation rates in individual-based simulations.** From top to bottom, rows of panels show data from simulations with population sizes $N = 100$, 1,000, and 10,000. From left to right, columns of panels show data from simulations with population mutation rates of $N\mu = 0.01$, 0.1, and 1. To obtain the data in each panel, we simulated the evolution of 1,500 populations for 20,000 generations each. Each circle represents data for one of the 720 phenotypes other than the starting phenotypes. In each panel, the horizontal axis shows phenotype abundance, and the vertical axis shows phenotype encounter frequency $E_P$, the number of populations in which the phenotype reached a frequency of at least 10%. Both axes are logarithmic. A value of one was added to $E_P$ so that phenotypes never encountered can be shown. Red lines are least-squares linear regression lines on the logarithmic scales. Each panel also shows Spearman’s $\rho$ and the P-value of a test of the null hypothesis that $\rho = 0$. Encounter frequency increases with phenotype abundance across all tested population sizes and population mutation rates.

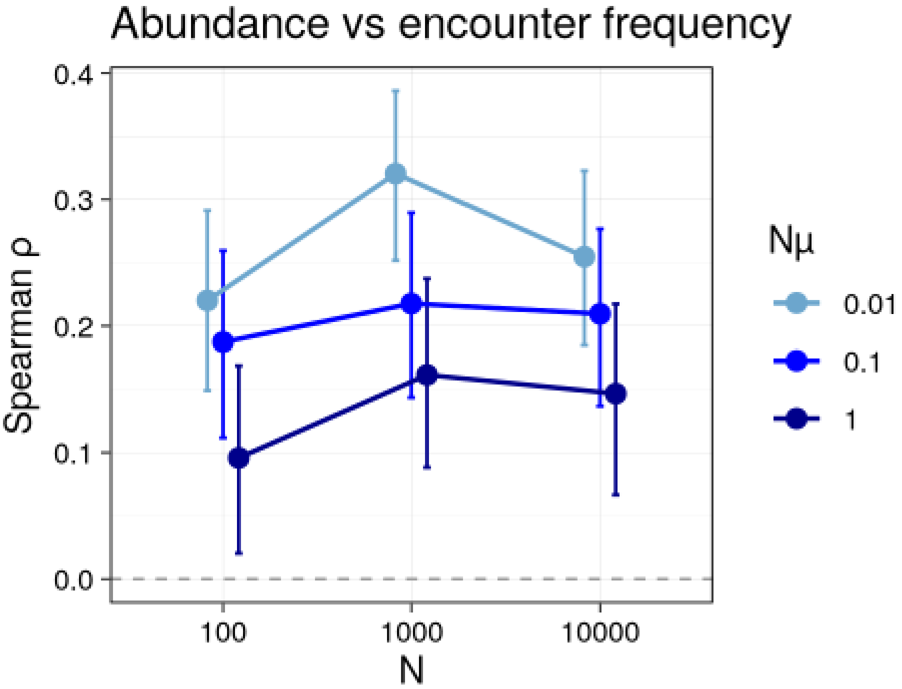


**Figure S10. Correlation between phenotype abundance and encounter frequency in individual-based simulations.** Circles show the Spearman’s rank correlation coefficient $\rho$ (vertical axis) between phenotype abundance and encounter frequency $E_P$ for population sizes N = 100, 1,000, and 10,000 (horizontal axis). Colors indicate population mutation rates $N\mu$ = 0.01, 0.1, and 1. Lines connect estimates obtained at the same population mutation rate. Error bars show 95% confidence intervals obtained by bootstrapping (2,000 resamples). The dashed horizontal line indicates $\rho = 0$.

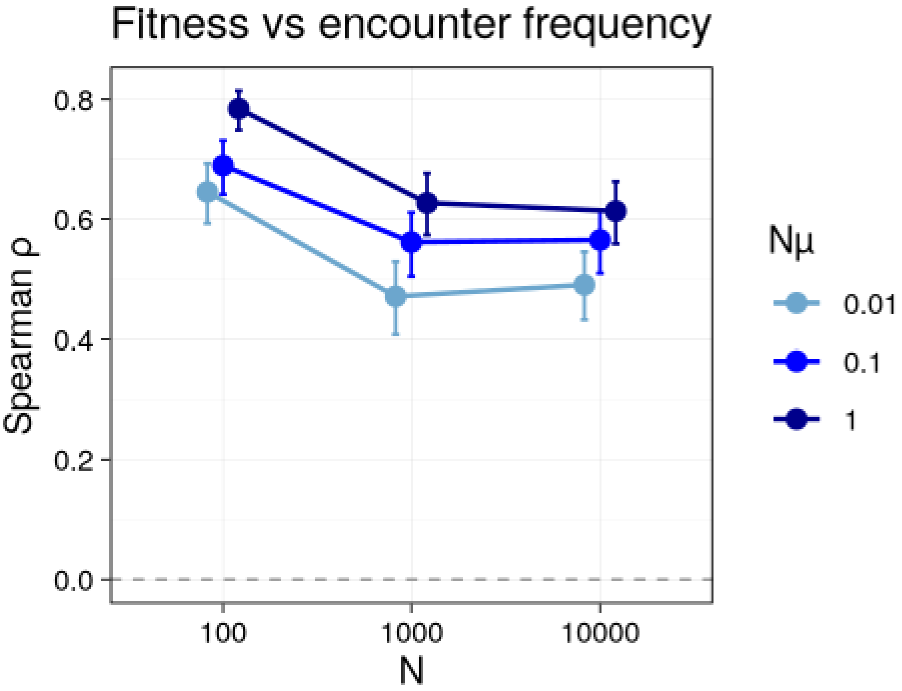


**Figure S11. Correlation between phenotype fitness and encounter frequency across evolutionary conditions.** Circles show Spearman’s rank correlation coefficient $\rho$ (vertical axis) between phenotype fitness and encounter frequency $E_P$ for population sizes N = 100, 1,000, and 10,000 (horizontal axis). Colors indicate population mutation rates $N\mu$ = 0.01, 0.1, and 1. Lines connect estimates obtained at the same mutation rate. Error bars show 95% confidence intervals obtained by bootstrapping (2,000 resamples).

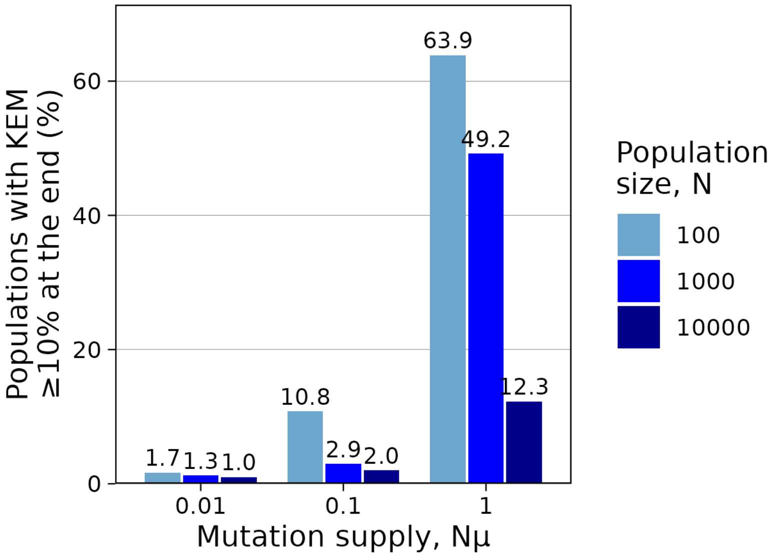


**Figure S12. The global fitness peak KEM is reached more often when the mutation supply is high.** Bars show the percentage of 1,500 simulated populations in which the global peak phenotype KEM had a frequency of at least 10% in the last generation of the individual-based simulations (vertical axis), for population sizes $N = 100$, 1,000, and 10,000 (horizontal axis), and population mutation rates $N\mu = 0.01$, 0.1, and 1. For comparison, only 0.7% of adaptive walks in the SSWM regime reach the global peak KEM.
